# RNAtwine: predicting conformers and complexes of RNA nanostructures from their design

**DOI:** 10.64898/2026.12.07.772020

**Authors:** C. Geary, K. Göpfrich

## Abstract

Cryo-electron microscopy (cryo-EM) shows that RNA nanostructures twist and bend away from their blueprint and assemble into multimers that were never designed, states that no method predicts. We present RNAtwine, a minimal elastic model of RNA with one site per nucleotide, calibrated to single-molecule mechanics of double-stranded RNA and to deposited structures. From a design, RNAtwine builds each discrete state, relaxes it, ranks it by energy and writes it as an all-atom model. For 6HB-C, a bundle with two conformers and two dimers solved by cryo-EM, one search of 20 states recovers all four, and the two observed joins are the lowest in energy. Relaxation brings every origami design closer to its cryo-EM structures, and fibers, rings and re-engineered natural RNAs relax into the shapes seen by microscopy. Relaxing models further, into cryo-EM maps, can distinguish dimers of similar shape and produce atomic models as starting points for refinement.

## Introduction

RNA origami builds nanostructures from a single RNA strand that folds as it is transcribed (Geary et al., 2014). Parallel A-form helices are joined laterally by crossovers and coaxially by kissing loops (KLs), short duplexes formed between two hairpins. Because the whole structure is encoded in a gene and expressed from a DNA template, it can be made and changed with the methods of molecular biology. The method now yields kilobase-scale scaffolds, filaments and cytoskeletons expressed in synthetic cells (Geary et al., 2021; Monari et al., 2025; Tran et al., 2025), and its structures function in cells and in serum (Pothoulakis et al., 2022; Krissanaprasit et al., 2019; Kristoffersen et al., 2026). Each of these uses depends on how precisely the three-dimensional shape of the structure can be designed.

Cryo-electron microscopy (cryo-EM) shows that these molecules often depart from their idealized shape: flat tiles twist into propeller-shaped sheets, helices bend at crossovers, and the clasped six-helix bundle 6HB-C is seen as a young and a mature conformer, depending on the time between transcription and imaging (McRae et al., 2023). 6HB-C also forms two kinds of dimer (Kristoffersen et al., 2026; Yadav et al., 2026), so a single design can fold and assemble into several products besides the intended one. Knowing which states a design can reach, and how they compare in energy, would help to design for the intended geometry and to identify the alternative states in cryo-EM data. It becomes indispensable for dynamic and switchable structures, whose function relies on moving between distinct states. For DNA origami, the elastic model CanDo predicts the shape of a design in minutes (Castro et al., 2011; Kim et al., 2012), and coarse-grained models such as oxDNA and oxRNA simulate assembly at greater cost (Šulc et al., 2014; Poppleton et al., 2021). For an RNA design, however, no model yet predicts the states it can fold and assemble into or compares their energies.

In RNA origami designs the KLs are drawn open, and as they close they pull on their helices and bend the structure around them. A clasping KL can close in either of two isomers, and copies of a design can join through any of several KLs between them, so each alternative lies in its own energy minimum and has to be built and relaxed separately.

RNAtwine is a minimal elastic model built for this task: it spreads the strain of closing loops through the whole structure and builds each alternative state explicitly. Because RNAtwine finds the energy minimum of an elastic network and is not a molecular dynamics simulation, it samples no thermal motion and includes no entropy. The relaxed energies therefore rank the accessible states by elastic strain, and which state predominates in an experiment also depends on entropy, ionic conditions and folding kinetics, which the model does not include.

We test the model against the nine deposited cryo-EM structures of RNA origami with a matching design (Supplementary Table S3), against the sequence-based predictor OpenFold3, and against cryo-EM and atomic force microscopy (AFM) of fibers, rings and natural RNAs re-engineered to assemble. For 6HB-C, a single search from the design builds a state for each of its cryo-EM structures and ranks the two observed dimer joins lowest in energy. Relaxed into cryo-EM maps, the predicted states also give starting points for building atomic models. RNAtwine is released as open-source software with a desktop application and a command-line interface.

## Results

### An elastic model of RNA nanostructures calibrated to RNA mechanics

RNAtwine reads the blueprint of an RNA origami design from pyFuRNAce(Monari et al., 2025), or a structure built or solved elsewhere, relaxes it as an elastic network to an energy minimum and writes the result as an all-atom model (Fig. 1a). Each nucleotide is represented by a single site at its center of mass. Within a duplex, three kinds of spring join these sites: backbone springs link successive nucleotides along each strand, rungs link the two nucleotides of each base pair, and diagonals cross each base-pair step, linking each nucleotide to the partner of its neighbor (Fig. 1b). Like the cross-braces of a ladder, the diagonals keep the duplex from shearing, so that it holds its shape as a stiff helix. A per-step helix term restrains the rise and twist of every base-pair step and couples them, and an axis-bend term sets how easily stacked helices bend. Each base-pair step bends about a hinge axis that is perpendicular to the helix axis and passes through it, so that the helix axis keeps its length and the base pairs stay in register as the helix bends (Fig. 1c). Helices exclude volume through a chain of capsules 1 nm in radius that bends with them, and a steric rule keeps nucleotides from overlapping.

**Figure 1.**
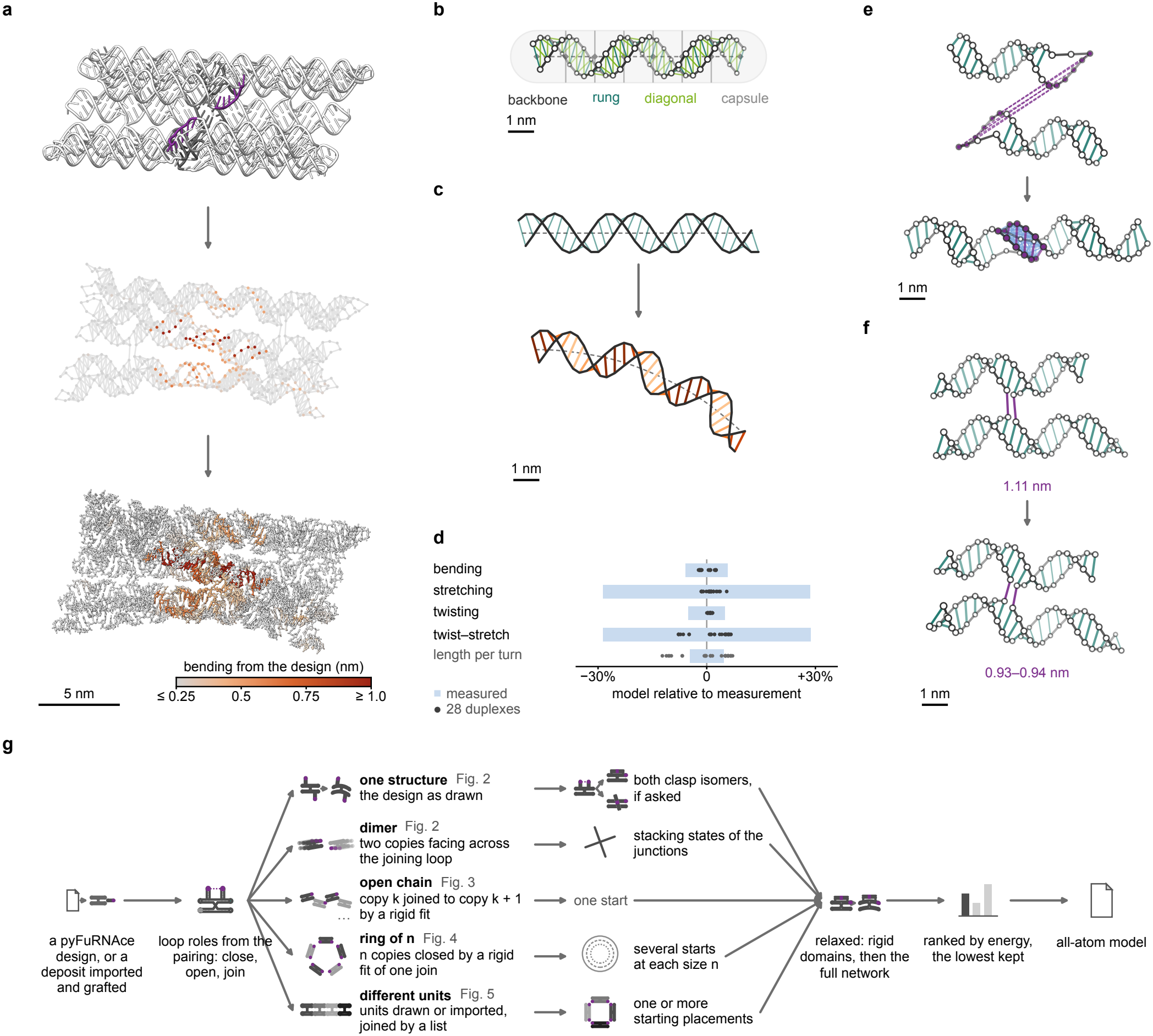
Working principle of RNAtwine. **a**, The 6HB-C bundle as designed in pyFuRNAce (gray; clasp purple, other KLs dark gray), the relaxed network, and the all-atom model written from it (2.5 mm per nm). Relaxed models are colored by how far the structure around each nucleotide has bent from the design; experiments are shown in blue and designs in gray (Methods). **b**, A helix: backbone steps (dark gray), base-pair rungs (teal), cross-diagonals (green; two per base-pair step, the stiff twist diagonal and the soft bend diagonal) and the capsules through which helices exclude volume (light gray). **c**, An ideal helix bent by 45^◦^: each step turns about an axis through the helix axis, so the helix bends without stretching (shading, each step’s share of the bend). **d**, Bending, stretching and twisting of 28 relaxed duplexes (dots) relative to single-molecule measurements at 298 K (bands; Abels et al., 2005; Lipfert et al., 2014); the change in length per added turn is not fitted. **e**, The clasp as designed (top; dashed, the six base pairs it will form) and closed after relaxation (bottom), at the geometry of a deposited KL (7PTQ; thin blue lines). **f**, One double crossover as designed and relaxed (crossing steps purple): drawn 1.11 nm apart, the joined nucleotides relax to 0.93–0.94 nm, and 88 deposited crossovers average 0.92 nm. **g**, The RNAtwine workflow, one row per kind of object: each run reads the design and the roles of its loops, places the copies, builds the states, relaxes and ranks them and writes all-atom models.

The parameters come from two kinds of data: the elastic constants of the helix are all fitted to single-molecule measurements of double-stranded RNA, its persistence length from AFM imaging and its response to force and torque in magnetic tweezers (Abels et al., 2005; Lipfert et al., 2014) (Fig. 1d; Supplementary Fig. S2). The geometry of KLs and crossovers and the freedom of stacked helices to twist are measured in deposited structures: crossovers in five cryo-EM structures of RNA origami, KLs in cryo-EM and NMR structures, and stacked helices in crystal structures of ribosomal RNA (Supplementary Fig. S3). KLs close onto templates taken from deposited loops of the same type (Fig. 1e), and crossovers rest at 0.92 nm, the mean of 88 crossovers in five RNA origami structures and about 0.2 nm tighter than in the design drawing (Fig. 1f). The bend and rotation of the helices at each crossover are restrained to the values measured in the same five structures, with stiffnesses set by how much those values vary between crossovers (Supplementary Note 1). The comparisons below depend little on these stiffnesses: raised 3- to 16-fold, they change the mean distance to the nine deposited structures by 0.03 nm (Supplementary Table S2). No constant is fitted to any of the comparisons that follow. The strain of closing the loops spreads through the whole structure: in 6HB-C it moves more than 60% of the nucleotides by over 0.5 nm (Fig. 1a).

Each isomer of a clasp, each stacking state of a four-way junction and each loop through which copies join gives a distinct state in its own basin of the folding energy landscape (Fig. 1g). Relaxation only descends to the bottom of the basin it starts in, so RNAtwine builds each state, and several starting placements of an assembly, before relaxing. RNAtwine relaxes a single structure, copies of one tile joined through a named loop as a dimer, ring, chain, tube or sheet, or different units joined through a list of KLs. Each relaxed state is reported with its energy and written as an all-atom model with covalent geometry in the range of deposited RNA structures (Supplementary Note 5).

Because the model has no entropy, no electrostatics or bound ions and no surface, it cannot say how a structure changes with salt, temperature or adsorption. Because a helix and its mirror image have the same distances between sites, a helix step under strong strain can turn left-handed, and every run reports such steps (Supplementary Note 1). A relaxation that stalls instead of converging marks a structure in which the restraints cannot all be met, as for the ZigZag-B-2X chain (Supplementary Fig. S8).

### Structures and states against cryo-EM maps

Relaxed as single structures, flat RNA origami tiles move toward their cryo-EM structures (McRae et al., 2023): the five-helix tile 5HT-B from 1.51 to 0.89 nm C1^′^ rms of 7PTS, and 5HT-A from 1.13 to 0.92 nm of 7PTQ (Fig. 2a, b). The three-tile 5HT-B sheet is drawn flat, but its design is not corrected for the twist of its helices, so the sheet twists as it relaxes, in the same sense as its cryo-EM map and at −2.2^◦^ against −2.8^◦^ per nm. The relaxed sheet lies 0.21 nm from the map on average, against 0.53 nm for the design (Fig. 2c). The map of the sheet is inverted, and at 6.5 Å it was deposited without an atomic model. Relaxed into its mirror image, the sheet comes to 0.13 nm of the density, with a map–model FSC of 12 Å, and its all-atom export provides that model (Supplementary Note 5; Supplementary Data 1). Relaxed from their designs, the models of this section lie 1.7 to 3.7 times closer to their seven structures than the predictions that OpenFold3 makes from the sequences alone (Supplementary Fig. S7).

**Figure 2.**
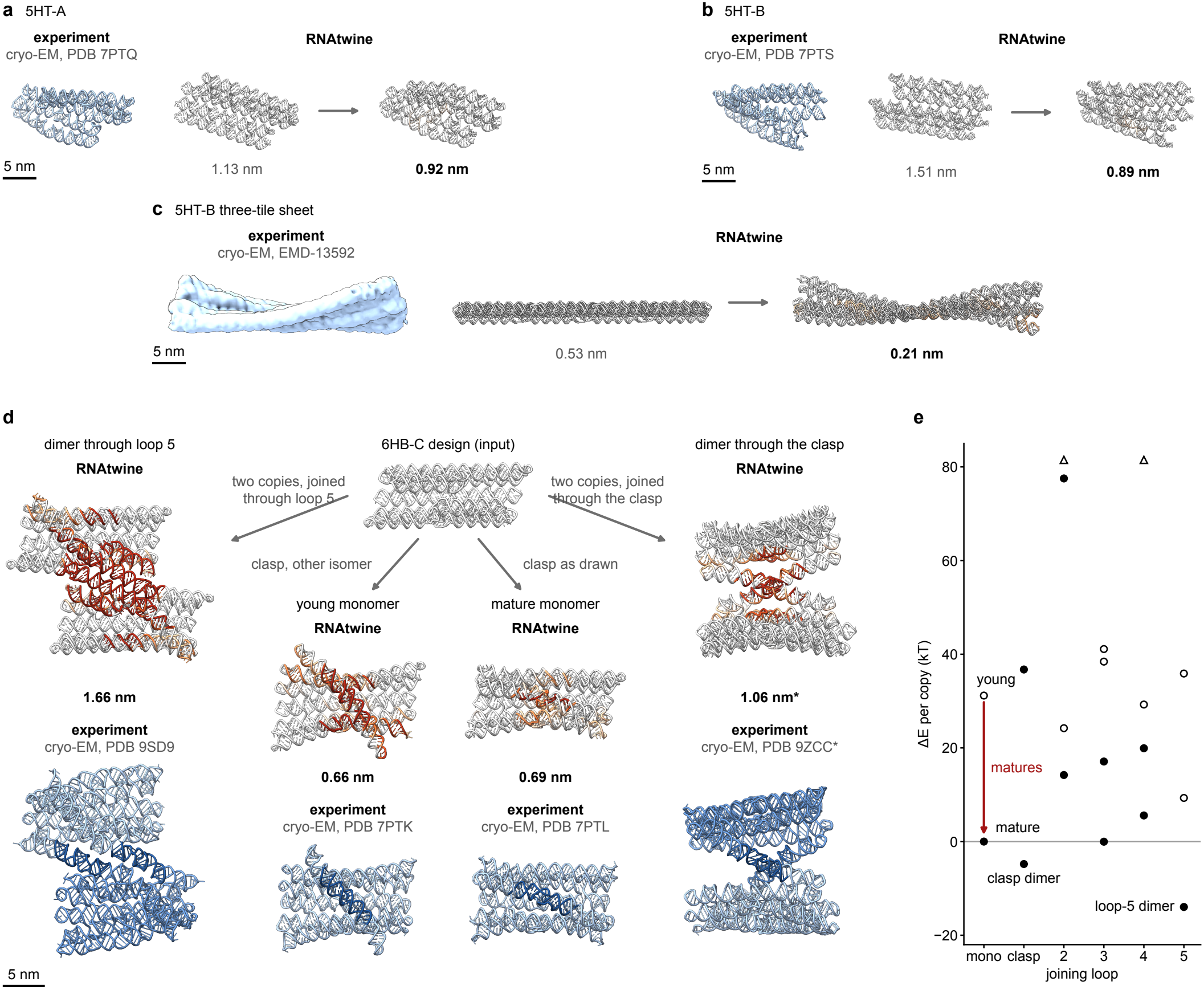
Single structures and states against cryo-EM. Experiments are blue, designs gray, and relaxed models are colored by their bending from the design (Fig. 1a). **a**–**c**, The experiment, the design given to RNAtwine and, after the arrow, the relaxed model, in one view at 1 mm per nm (5-nm bars); under each is its distance from the experiment, gray for the design and bold for the model (C1^′^ rms after superposition; in **c**, the mean C1^′^-to-density distance). **a**, 5HT-A against 7PTQ. **b**, 5HT-B against 7PTS. **c**, The 5HT-B three-tile sheet and its map EMD-13592, mirrored to the hand of the RNA, edge-on. **d**, The conformers and dimers of 6HB-C, all relaxed from one design (top center): each arrow names what was built before relaxing, and each relaxed model is shown above its cryo-EM structure, in one view at 1.25 mm per nm (5-nm bar). In the experiments the second copy of a dimer is a darker blue, and the arms of the swapped loop, or of the clasp in the monomers, are the darkest. The dimer through the clasp is turned 90^◦^ about the helix axis from the other views and is compared with 9ZCC by shape (*), because 9ZCC is of the twist-corrected design. **e**, The energy per copy of every state relative to the mature monomer (*k*_B_*T* = 4.28 pN nm) against the joining loop (mono, the two monomers; the clasp is loop 1; filled, clasp mature; open, clasp young; triangles, the two states above the axis, through loop 4 at +96 *k*_B_*T* and through loop 2 at +99 *k*_B_*T*). The red arrow marks the slow conversion of the young conformer into the mature one. Distances and energies are in Supplementary Table S3 and Supplementary Fig. S4.

The six-helix bundle 6HB-C is the RNA origami design with the most cryo-EM structures. It closes with a KL, the clasp, between hairpins at its two ends, and it has been solved as a young and a mature monomer (PDB 7PTK and 7PTL; McRae et al., 2023) and as two dimers. In each dimer one loop pairs with its partner half on the other copy instead of its own: loop 5 in 9SD9 and 9ZC8 (Kristoffersen et al., 2026; Yadav et al., 2026), and the clasp in 9ZCC, of the twist-corrected design (Yadav et al., 2026). Starting from the design, we relaxed the monomer with its clasp in each isomer and used each of the five loops in turn as the join of a dimer, with the clasp and the joining loop each in either isomer (Fig. 1g). Each dimer was started from three facing placements and searched over the stacking states of its junctions, and all 20 relaxations converged with every loop formed and no clashes, one of them after a second relaxation (Supplementary Note 2).

With the clasp as drawn the bundle relaxes to 0.69 nm C1^′^ rms of 7PTL, against 1.13 nm as designed, and with the clasp in its other isomer it relaxes to 0.66 nm of 7PTK (Fig. 2d). A relaxed model can also start the building of an atomic model into a map: relaxed into the 4.9-Å map of 7PTL using the density alone, the mature bundle comes to 0.28 nm of the atomic model deposited with it (Supplementary Note 5). The two conformers come from the two isomers of the clasp. The young conformer forms first and converts to the mature one slowly (McRae et al., 2023). In the model the mature conformer is the lower in energy, by 31.2 *k*_B_*T* per copy, and the two interconvert only if the clasp opens and closes again in its other isomer, which would explain why the conversion is slow.

The dimer joined through loop 5 with the clasp mature is the lowest state of the search and lies 1.66 nm from 9SD9, down from 5.03 nm as placed (Fig. 2d). Every dimer through another loop, or through loop 5 with the clasp young, lies 3.8 nm or more from 9SD9. The two deposits of this dimer, 9SD9 and 9ZC8, were solved from RNA carrying different chemical modifications and lie 1.58 nm from each other. In the lowest junction state of this dimer, J10, the four-way junction next to loop 5, switches stacking partners, the switch that Yadav et al. (2026) find lets loop 5 pair between copies in the modified dimers.

The energies also rank the loops through which two copies can join (Fig. 2e): per copy, the loop-5 dimer is 14.0 *k*_B_*T* below the mature monomer and the clasp dimer 4.8 *k*_B_*T* below it, while the lowest dimers through loops 3, 4 and 2 lie at 0.0, +5.6 and +14.2 *k*_B_*T*. The two dimers seen by cryo-EM are the ones joined through the two loops that give the lowest energy. They are also the two loops whose partner half is transcribed last, and so stay open longest while the strand folds, free to pair with another copy (Supplementary Fig. S4b). By shape, the relaxed clasp dimer lies 1.06 nm from 9ZCC, with its two copies at the spacing and nearly the angle of the deposit (10.0 against 9.9 nm and 28^◦^ against 31^◦^; Fig. 2d). By shape alone, a dimer through loop 4 matches 9ZCC as closely as the clasp dimer, but it lies higher in energy (Fig. 2e; Supplementary Note 2). Relaxed into the map of 9ZCC, the two dimers separate: the clasp dimer comes to 0.46 nm of the deposit and the loop-4 dimer to 0.87 nm (Supplementary Note 5). The search also returns unobserved dimers, candidates to look for in existing data sets (Supplementary Fig. S5).

### Chains, rings and networks of rings

When identical tiles join through one loop, RNAtwine joins each copy to the next by a rigid fit of that loop and relaxes the chain as a whole (Fig. 1g). For the ROAD tiles (Geary et al., 2021), tiles whose joins twist each tile relative to the last form fibers, as seen on mica (Fig. 3a), and tiles whose joins bend in the tile’s plane close into rings (Fig. 4c). Strips whose copies alternate two interfaces relax into the fibrils imaged by AFM (Fig. 3b), and ladders joined through branched KLs (bKLs; Liu et al., 2020) relax into the straight, curved and helical ladders of the published images (Fig. 3c; Supplementary Fig. S8).

**Figure 3.**
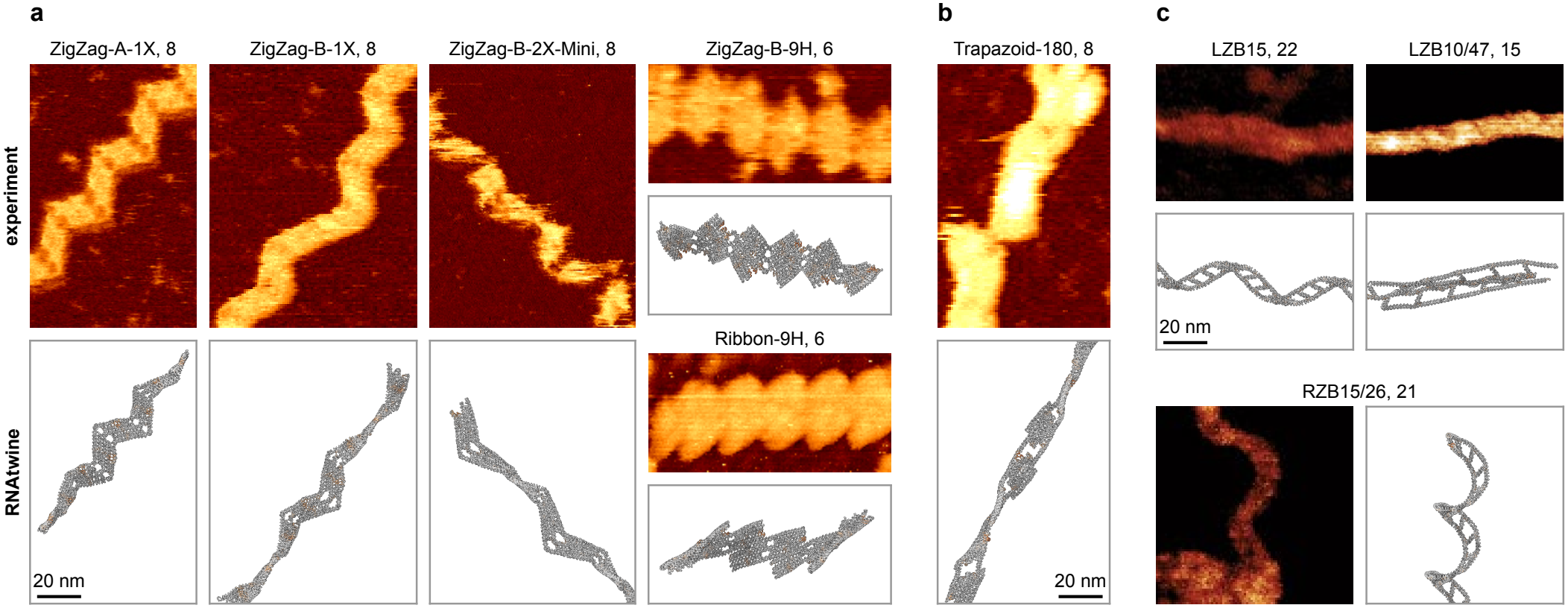
Chains and fibers. Each experiment is shown above its relaxed model (framed; colored as in Fig. 1a) at 1/4 mm per nm (20-nm bars), except RZB15/26, which is beside its model; labels give the number of copies relaxed. Every model lies flat, as on mica, and each window lies within the published field, so longer models run out of it (Methods). **a**, ROAD chains: raw AFM height on mica (Geary et al., 2021) above the relaxed open chains. **b**, The ROAD Trapazoid-180 strip, whose copies alternate two interfaces, under raw AFM height on mica (Geary et al., 2021). **c**, bKL ladders with the AFM of Liu et al. (2020), shown as printed. Every model in this figure converges, and further chains, strips and ladders are in Supplementary Fig. S8.

**Figure 4.**
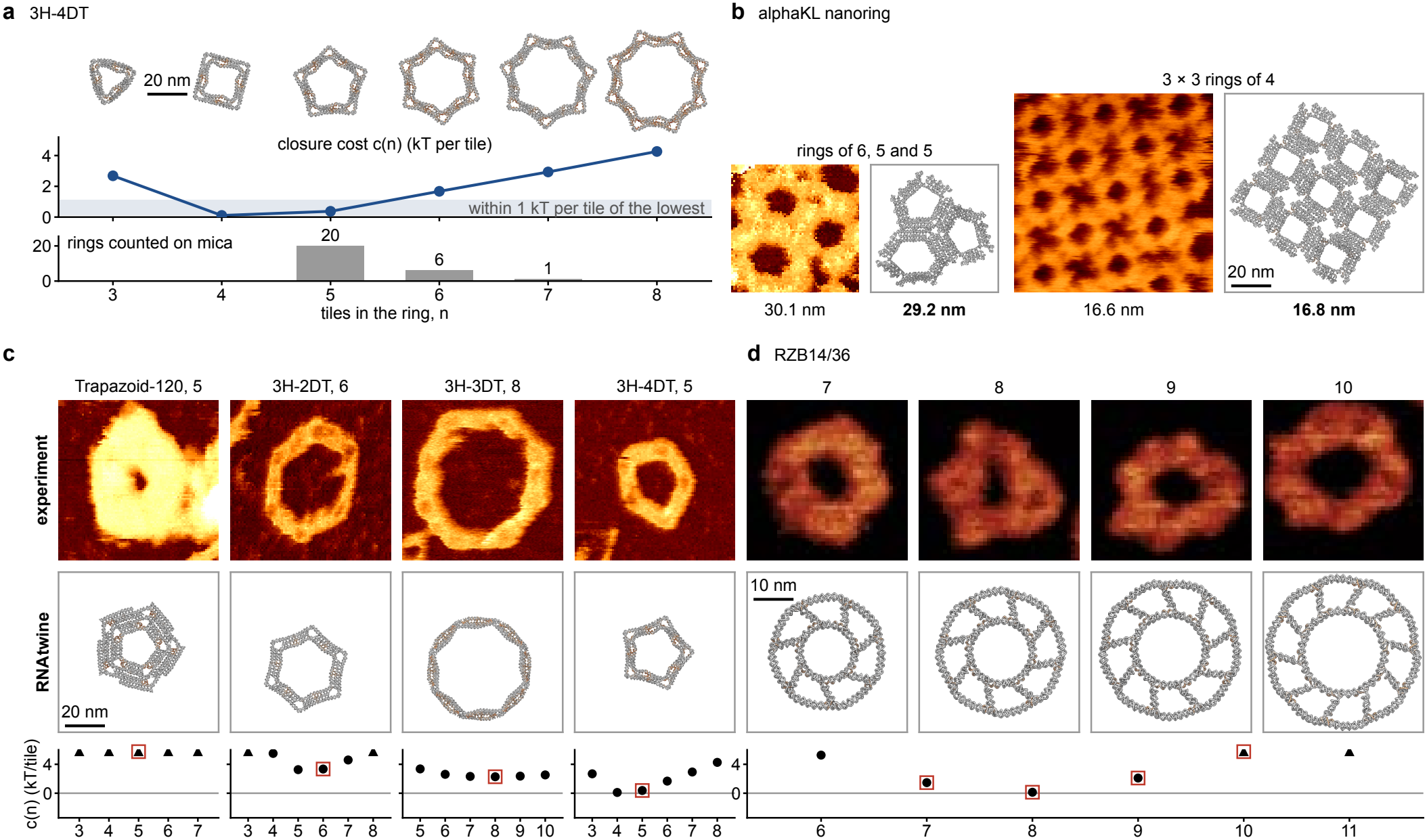
Rings of identical copies and networks of rings. Models are colored as in Fig. 1a and lie flat, as on mica; images keep their own pixels (Methods). **a**, The ring series of the ROAD tile 3H-4DT on one axis of ring size *n*: the relaxed rings (top; 20-nm bar), the closure cost per tile *c*(*n*), the energy per tile of a ring above what each added tile contributes to an open chain (middle; shaded, within 1 *k*_B_*T* per tile of the lowest), and the rings counted on mica in the scans of Geary et al. (2021) (bottom). **b**, Two assemblies of the alphaKL nanoring of Geary et al. (2026), each to the right of the raw AFM height (1/4 mm per nm) and built from rings relaxed alone and relaxed again as one: three rings of six, five and five copies at one vertex, and a 3 × 3 sheet of rings of four. Under each is one spacing, in the image and in the model (bold): the distance between the three holes at the vertex, in the model measured through the shared edges of its rings, and the distance between nearest holes of the sheet (Methods). **c**, ROAD rings at their published sizes under raw AFM height at the scanner’s nominal calibration (1/4 mm per nm; 20-nm bar). **d**, The bKL rings of RZB14/36 at its published sizes under the AFM of Liu et al. (2020) (1/2 mm per nm; 10-nm bar). Below each ring of **c** and **d** is the closure cost of its design against *n* (red square, the size shown; triangle, off scale). Every ring of every size is in Supplementary Fig. S9.

In a ring of identical copies every join is the same, so the size is left to the tile. On mica each tile forms rings of several sizes at once (Geary et al., 2021), in proportions that also depend on entropy and on the RNA concentration. What RNAtwine predicts is the strain of closing each size: the closure cost *c*(*n*), the energy per tile of a ring of *n* tiles above that of the same tiles in an open chain (Methods). Sizes whose closure cost lies within about 1 *k*_B_*T* per tile of the lowest close about as easily as the lowest and can all form, and sizes well above it should not. For 3H-4DT, the 27 rings we could count in the published scans have five, six or seven tiles (20, six and one). The count falls as the closure cost rises, by 1.30 and 2.56 *k*_B_*T* per tile from five tiles to six and seven (Fig. 4a). Rings of four close 0.27 *k*_B_*T* per tile more easily than rings of five in the model but are rare on mica, which is the part of the answer that entropy and concentration give. For 3H-3DT and Trapazoid-120 the published size is the model’s lowest, and for 3H-2DT and 3H-4DT it lies within 0.3 *k*_B_*T* per tile of the lowest (Fig. 4c). 3H-3DT closes at every size from six to ten tiles within 0.34 *k*_B_*T* per tile, and on mica its rings are the most varied in diameter (Supplementary Note 4). At their published sizes, the relaxed ROAD and bKL rings match the shapes of the published images (Fig. 4c, d; Supplementary Fig. S8), and on mica the ROAD rings are 12–27% wider than the models, by a similar factor for every tile and size (Supplementary Table S5). Rings also join edge to edge: nanorings that carry the alpha kissing loop (alphaKL; Geary et al., 2026) tile into networks on mica. Assemblies built from relaxed rings have the spacings of those networks: 29.2 against 30.1 nm between the holes at a vertex of rings of six, five and five, and 16.8 against 16.6 nm between the holes of a sheet of rings of four (Fig. 4b).

### Different units and natural RNAs

Assemblies can also join units of different kinds, drawn or taken from natural RNAs: a list names each KL between them, and the assembly is relaxed as one object (Fig. 1g). In the ROCK method, KLs grafted onto a natural RNA assemble it into a ring rigid enough for cryo-EM (Liu et al., 2022). To build such an assembly, RNAtwine imports the deposited RNA as a design, holds its tertiary core at the deposited geometry, and writes it out as a blueprint onto which KLs can be grafted. We built all four ROCK assemblies this way, grafting the KL halves at the published sites (Fig. 5a). The *Tetrahymena* intron dimer and two of the three trimers match the copy spacing of their cryo-EM maps to within 5%, the trimers tighter than their maps and the dimer 3% wider (Supplementary Table S6). The *Tetrahymena* trimer, whose join asks the most of its loops, closes 24% tighter than its map (Supplementary Note 4).

**Figure 5.**
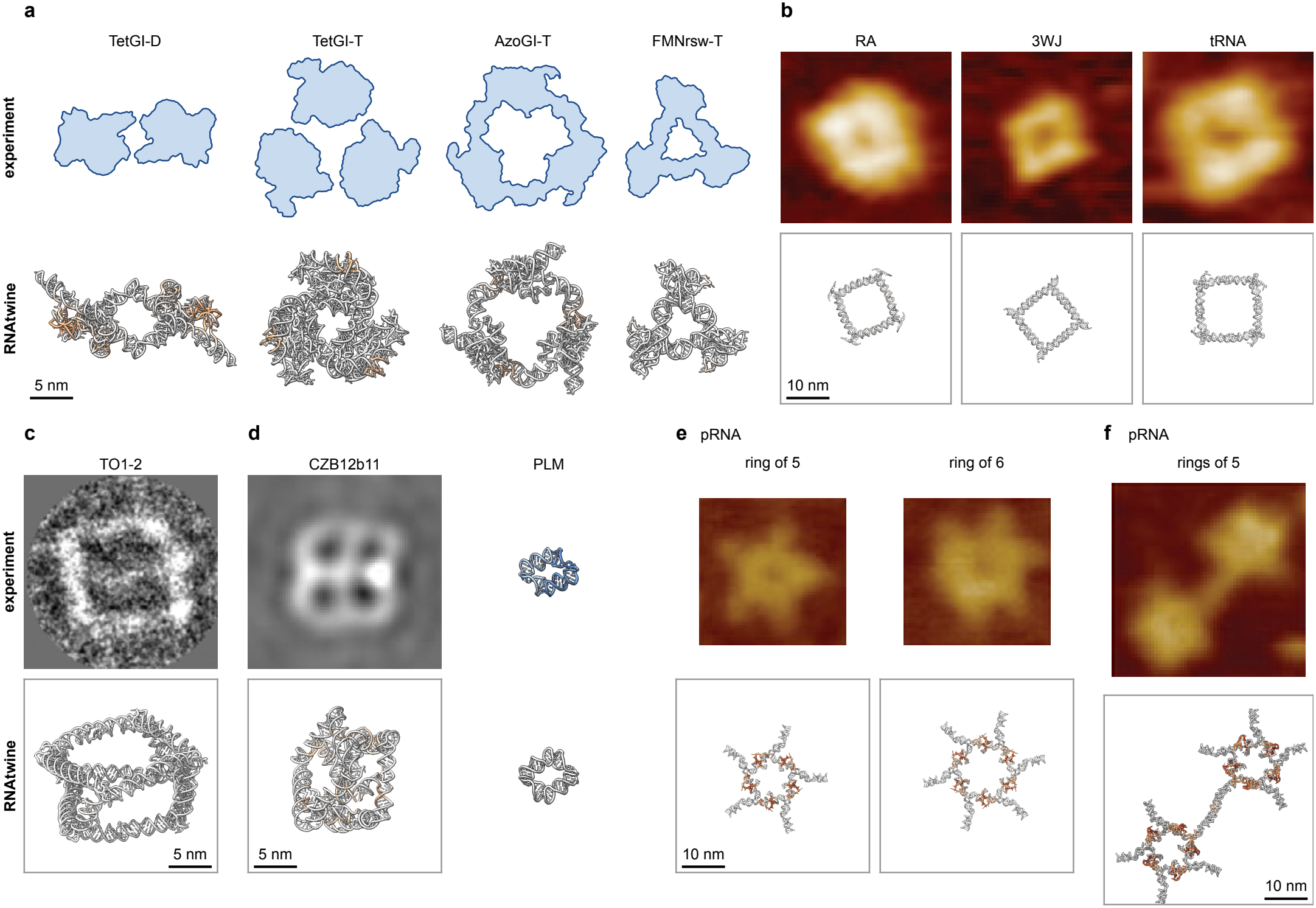
Assemblies of different units and re-engineered natural RNAs. Each experiment is shown above its relaxed model (colored as in Fig. 1a): electron microscopy and crystallography (**a**, **c**, **d**) at 1.2 mm per nm (5-nm bars) and AFM (**b**, **e**, **f**) at 0.6 mm per nm (10-nm bars). **a**, The ROCK assemblies of Liu et al. (2022), the TetGI-D dimer and the TetGI-T, AzoGI-T and FMNrsw-T trimers, under their cryo-EM maps (EMD-24282 to EMD-24285, in projection down the symmetry axis); copy spacings are in Supplementary Table S6. **b**, Three tectoRNA squares of Severcan et al. (2009), the RA-, 3WJ- and tRNA-squares (AFM, dried on mica). The RA square is relaxed from the placement that RNAtwine builds from its joins, the other two from flat starts. **c**, A cryo-EM class average of the TO1-2 antiprism (Severcan et al., 2010) above the model of eight tRNA units, in the view fitted to the projection of their reconstruction (Supplementary Fig. S10). **d**, Left, the CZB12b11 bKL cage of four tiles under its cryo-EM class average (Liu et al., 2020), in the fitted view, 62^◦^ from the four-fold axis of the cage. Right, the dimeric parallelogram PLM of Liu et al. (2021): its 2.16-Å crystal structure 7JRR (the second copy a darker blue) above the model relaxed from the tile as drawn, viewed down the dimer’s two-fold axis. The model lies 0.34 nm C1^′^ rms from 7JRR; it bends at most 0.12 nm from the design, below the first step of the color scale, and so is gray (Supplementary Fig. S6). **e**, pRNA rings of Shu et al. (2013) of five and six subunits (the ring of seven is in Supplementary Fig. S8); the AFM insets of **e** and **f** are drawn at a scale estimated from the field image (Methods). **f**, Two pRNA rings of five subunits joined foot to foot by a 6-bp palindromic duplex, under the AFM of a particle of Shu et al. (2013) and viewed along the mean of the two ring planes (21^◦^ apart). Pairs of rings of six and seven subunits are in Supplementary Fig. S8.

Assemblies of different drawn units close in the same way: three tectoRNA squares, each of four different units (Severcan et al., 2009), and the TO1-2 antiprism of eight tRNA units (Severcan et al., 2010) relax with every join formed (Fig. 5b, c). A tetrameric cage of bKL tiles has the size of its cryo-EM class average, and a flat dimer of tiles joined by two KLs, relaxed from its design, lies 0.34 nm from its 2.16-Å crystal structure (7JRR; Liu et al., 2021; Fig. 5d; Supplementary Note 3). The pRNA rings of Shu et al. (2013), built from the packaging RNA of a deposited phi29 motor (7JQQ; Woodson et al., 2021), close with every join formed at each designed size (Fig. 5e; Supplementary Fig. S8). Two of these rings joined foot to foot form the two-lobed particles seen by AFM (Fig. 5f; Supplementary Fig. S8).

### Using RNAtwine

RNAtwine runs as a desktop application and as a command-line program over one pipeline, so a run made in the application and a scripted run give the same numbers (Fig. 6; Supplementary Note 6). The application opens a design as drawn, or imports a structure in PDB, mmCIF or oxRNA format. It marks each KL so that its role, to close, stay open or join another copy, can be set before anything is solved (Fig. 6a). A relaxation is drawn as it runs and is reported by four numbers: the energy, how the solve ended, the hard clashes and the KLs formed (Fig. 6b). So that a large object can be built in steps, relaxed structures can be joined: tiles or rings from earlier runs are placed by a rigid fit at their joins and relaxed again as one assembly (Fig. 4b). A design can also be edited in place, by changing a stem’s length or sliding a loop or motif along its helix, and relaxed again from its current shape. Any run can be compared with another run, with a deposited structure or with a cryo-EM map, with each nucleotide colored by its distance from the reference (Fig. 6d). A relaxation can also be run into a cryo-EM map, with the density as one more term of the energy, weighted by the noise that the model leaves unexplained (Methods). So that a script or an AI agent can also make the pictures of a run, the application draws the same 3D view to an image file from the command line, without a window or a GPU (Fig. 6c). RNAtwine also colors each nucleotide by its harmonic thermal fluctuation about the minimum at 310 K and writes this flexibility into the exported all-atom model (Fig. 6c). On a laptop without a GPU, a 6HB-C monomer relaxes in under a minute and the search over its states in a few CPU-hours. The program has an online manual (https://biophysical-engineering-group.github.io/RNAtwine-Manual/) and ships with a skill that lets AI coding agents run it from plain-language requests (Supplementary Note 6).

**Figure 6.**
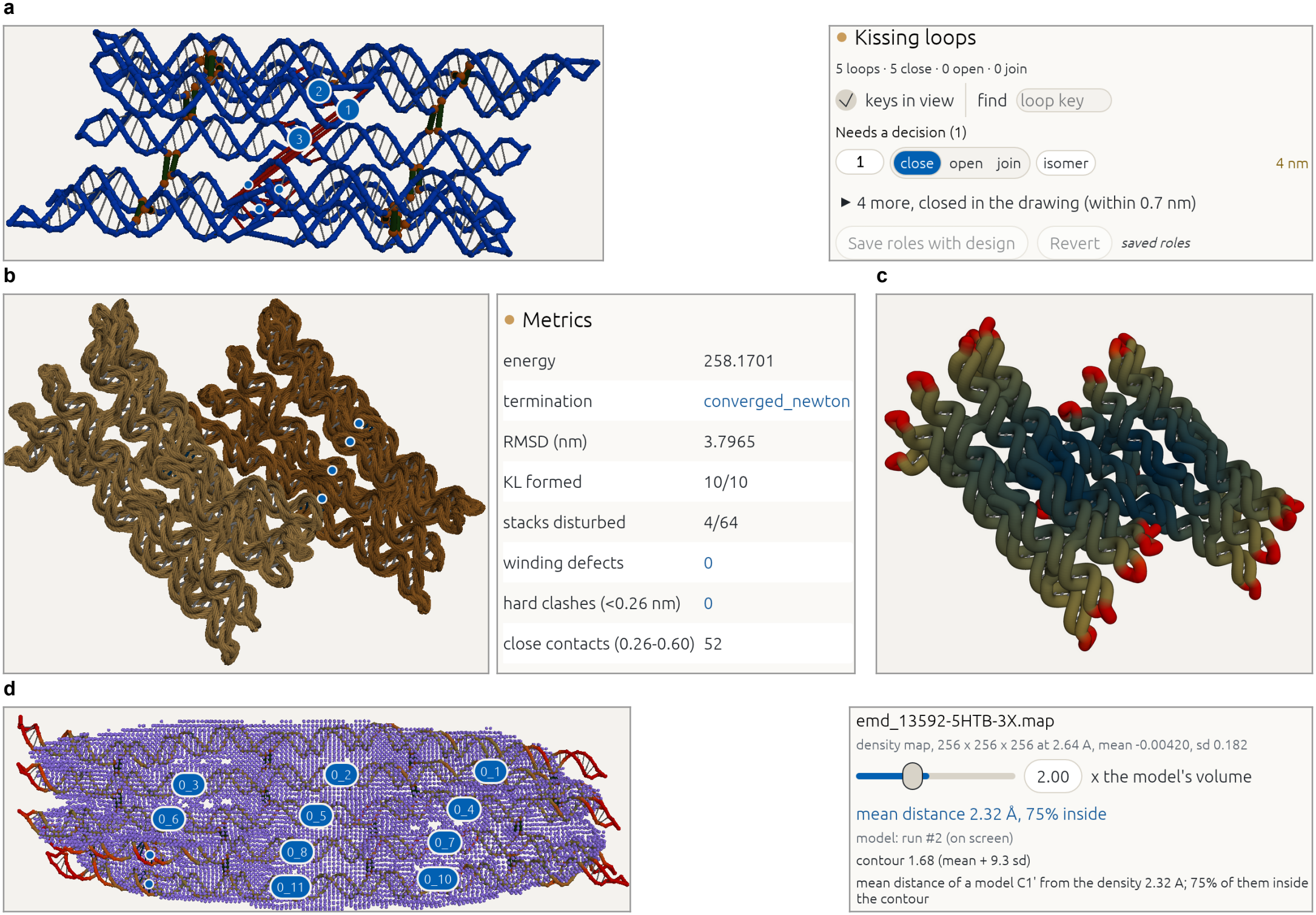
What the RNAtwine application shows about a structure. **a**, **b**, **d**, Crops of the application’s 3D view beside the part of its side panel that the view is read with, at one scale. **a**, The 6HB-C design opened as drawn, with handles that mark its KLs, and the table in which each KL is given its role: loop 1, drawn 4 nm open, is set to close. **b**, Two copies joined through loop 5 and relaxed, drawn as twine with one color per copy, and the report of the run: its energy, how the relaxation ended, the KLs formed and the hard clashes. **c**, The same assembly colored by flexibility, the harmonic root-mean-square fluctuation of each nucleotide at 310 K, from blue (2nd percentile of the structure) to red (98th) on a logarithmic scale; drawn from the command line without a window or a GPU, as plain tubes, at 0.88 of the scale of **b**. **d**, The relaxed three-tile 5HT-B sheet in its cryo-EM map EMD-13592 (dots, the contour of the map), each nucleotide colored by its distance from the map, and the result of the fit. The application fits the map and its mirror image and here keeps the mirror image, the hand of the RNA (Fig. 2c).

## Discussion

RNAtwine predicts, from a design, the states an RNA nanostructure can fold and assemble into, each in its own basin of the folding energy landscape, and how they compare in energy. For 6HB-C, one such search from the design finds the states that took several cryo-EM studies to observe. Because a single structure relaxes in under a minute, a search of this kind can be run on every variant of a design before it is made. The energies of the closures show, for example, whether a redesigned clasp favors one isomer, and the twist and curvature of each relaxed variant show how its twist correction, crossover geometry and connecting arms should be tuned.

The model leaves out what would need sampling or time: the entropy that sets how often each state forms, the folding pathway that decides which state a molecule enters first, and the ions and surfaces that shift both. These are hard to add without losing the speed that makes a search over states possible, but each state that RNAtwine finds is written as an oxRNA configuration (Šulc et al., 2014; Poppleton et al., 2021) and as an all-atom model, from which a simulation that includes them can start (Supplementary Note 5).

Because structural data on RNA are scarce (Schneider et al., 2023), and six of the ten RNA nanostructures compared here are of one design, RNAtwine takes its constants from the mechanics of double-stranded RNA and from motifs that recur across deposited RNAs, and each new structure is a test of the model. For cryo-EM of a heterogeneous sample, or a map that does not look like the design, RNAtwine builds a starting model for each state that the design can reach. Fitted into the classes of a reconstruction, these states tell a monomer from a dimer and one conformer from another, and relaxed into a map, each becomes a model of what the map contains (Supplementary Note 5). The same search then tells a designer what a design can form and a microscopist which of those states a map contains.

## Methods

Supplementary Note 1 lists the energy terms and their constants, and Supplementary Note 5 describes how the all-atom model is built.

### Designs and imported structures

RNAtwine reads a design from the files that pyFuRNAce exports: an oxDNA configuration, a topology and the dot-bracket structure, whose pseudoknot table pairs the KLs. So that the crossovers are drawn undistorted, a design whose KLs close during relaxation is exported with these KLs drawn open. Every KL has a role before a run: one whose halves are drawn within 4.15 nm of each other closes on its own tile, one that joins copies in an assembly is a join, and the user sets the role of any other. Deposited structures and models built by other programs are imported from PDB or mmCIF files or from oxRNA configurations. Base pairs and KLs are read from the coordinates, and every paired region of two or more base pairs is rebuilt as an ideal A-form helix. The tertiary core, the unpaired nucleotides that hydrogen bonds or base stacking hold in place, is locked at its imported geometry (Supplementary Note 1). So that KLs can be grafted onto an imported structure, RNAtwine writes it as a pyFuRNAce blueprint, which pyFuRNAce reads back and exports to within 0.01 nm of the import. A single-stranded tail that will pair in a duplex join between copies is placed as a continuation of the helix from which it extends, so that the join is built straight.

### Model

Each nucleotide is one site, at its center of mass, and each duplex is a truss of backbone steps, base-pair rungs and cross-diagonals (Fig. 1b). A per-step helix term restrains the rise and twist of each base-pair step and couples them. So that every step resists twist as firmly as a step inside a duplex, even on a softened clasp stem, the torsional stiffness of each step is a fixed total minus the stiffness that the truss already gives that step. Where one helix stacks on the next, at a nick, a bulge, a junction or a duplex join between copies, the fixed total is the twist stiffness measured at 79 such stacks in ribosomal RNA, 65–199 pN nm rad^−2^ (Supplementary Fig. S3). An axis-bend term sets the bending stiffness of each helix, whose steps bend about an axis through the helix axis (Fig. 1c). The helix constants are fitted to single-molecule mechanics of double-stranded RNA at 298 K (Kebbekus et al., 1995; Abels et al., 2005; Lipfert et al., 2014) (Supplementary Fig. S2). Relaxed in the model, a duplex of 40–160 bp has a bending persistence length of 59–62 nm, a stretch modulus of 345–369 pN, a twist persistence length of 100 nm and a twist–stretch coupling of 10.6–12.3.

Crossover geometry and stiffness are read from five deposited RNA origami structures, 7PTL, 7PTK, 7PTQ, 7PTS and 7QDU (Supplementary Table S1): the crossover step rests at 0.920 nm, the mean of their 88 crossovers. KLs close onto templates taken from deposited loops: 6-bp 180KLs onto 7PTQ, branched KLs onto 8TVZ and 7-bp 120KLs onto the NMR ensemble 1BJ2. At each crossover, a bend restraint holds the angle between the two helices, a rotation restraint resists their turning about the crossover, and a roll restraint resists the turning of each helix about its own axis. Crossovers at natural multi-way junctions take none of these restraints, and in an imported structure the steps of such a junction keep their imported lengths. In the deposits, the helices at a crossover bend away from each other and cross at a larger angle than in a drawing: the median bend is 8.4^◦^, and the mean rotation is 12.2^◦^ beyond the drawn angle. So that the model takes this geometry, a final stage relaxes each structure again with these two values as the rests of the bend and the rotation. The rests act only in this stage because, applied from the start of the relaxation, they pull 6HB-C out of its young conformer. The bend, the rotation and the roll each take the stiffness *k*_B_*T*/*σ*^2^ that corresponds to the spread *σ* of that angle among the deposited crossovers: 121, 23 and 22 pN nm rad^−2^. Because this spread also contains the error of the cryo-EM models and the differences between one crossover and another, each stiffness is a lower bound. Supplementary Table S2 repeats nine of the comparisons with deposited structures at stiffnesses 3 to 16 times higher and a rotation rest of 16^◦^. The mean distance rises by 0.026 nm, with five comparisons farther and four closer, and single comparisons change by up to 0.23 nm. Because the junction that carries a clasp is drawn for the open loop and has to turn as the loop closes, the crossover restraints on a clasp’s stems are scaled by 0.01 throughout the relaxation. This scale is an assumption of the model and not a measurement, and Supplementary Note 1 tests other values.

Helices exclude volume as chains of capsules of radius 1.00 nm, and a steric rule penalizes any two unpaired, non-neighboring sites closer than 0.28 nm. This distance lies slightly below the closest such approach in 36 deposited structures, and two sites closer than 0.26 nm are reported as a hard clash. Every parameter is used unchanged for every structure in this paper, and energies are given in units of *k*_B_*T* at 310 K (4.28 pN nm).

### States and assemblies

The other isomer of a clasp is built by turning its hairpins 180^◦^ about their stem axes. Where a loop joins copies, each terminal four-way junction that carries the loop is solved in each of its stacking states. Copies are cut from the drawn tile and placed by a rigid fit of the joining loop. A dimer starts from three placements, with the copies facing each other across the joining loop at 3, 4 and 5 nm. Rings start from flat belts about the join’s screw axis at two radii, from the ring construction and from the bent middle copy of a relaxed short chain. Open chains start from that bent copy, repeated along its screw axis at seven twists from −1.5^◦^ to +1.5^◦^ per copy. Rings of identical copies, dimers included, are solved with exact cyclic symmetry (Supplementary Note 1). Assemblies of different units are joined through an explicit list of loops and started from one or more placements. In every case each start is relaxed, and the relaxation that ends at the lowest energy is kept. So that its halves can turn into register, a loop whose halves are apart at the start is held by its rungs alone until they meet. The closure cost per tile of a ring of *n* tiles is *c*(*n*) = *E*_ring_(*n*)/*n* − *s*, where *s*, the energy that each added tile contributes to an open chain, is the slope of a line fitted to the open-chain energies against the number of tiles. Ring sizes are compared by how far *c*(*n*) lies above the lowest closure cost of the series, a difference in which *s* cancels.

### Relaxation and all-atom export

A relaxation first moves domains as rigid bodies joined by bendable helices. The full network is then minimized with L-BFGS-B (Byrd et al., 1995; Zhu et al., 1997), preconditioned by the exact Hessian, in stages that raise the stiffnesses to their full values. A relaxation has converged when it passes the gradient test or the Newton-decrement test, and no run reaches the iteration cap of 4 × 10^6^ (Supplementary Note 1). The gradient test requires the largest gradient component to fall below 10^−3^ pN. The Newton-decrement test requires the Newton decrement to fall to 0.1 *k*_B_*T* with the energy no longer falling and the largest gradient component below 1 pN. The all-atom export places each stack as an ideal A-form helix, bent as in the network, and each KL as a rigid unit from its deposited loop, and then builds and repairs the loops and the backbone. Because a network with one site per nucleotide cannot see atomic overlaps, a final steric relief clears them, moving the heavy atoms by 0.3–0.4 Å rms while it holds the covalent geometry at its ideal values (Supplementary Note 5).

### Comparison with experiment

Models are compared with deposited structures by the C1^′^ rms after least-squares superposition (Kabsch, 1976), residue for residue after the sequences are checked to be identical, and with maps by the mean C1^′^-to-density distance. We ran OpenFold3 0.4.4 (The OpenFold3 Team, 2026) with its preview2 weights on the sequence alone, without alignments or templates (Supplementary Note 3). For the ROCK assemblies, copy spacing is measured in the same way on the map and on the model (Supplementary Note 4). Models are placed in cryo-ET tomograms by rigid fits in UCSF ChimeraX (Goddard et al., 2018; Pettersen et al., 2021; Meng et al., 2023) and scored by correlation about the mean.

All experimental data are from published work. Where we had the original AFM scans, for the ROAD and alphaKL assemblies of Geary et al. (2021) and Geary et al. (2026), the models are compared with the leveled scan at the scanner’s nominal lateral scale instead of the printed image. Published images keep their original pixels, and each is scaled by the source figure’s scale bar, by a calibrated field image or, where neither exists, by an estimate from the field image. Only the pose and position of the model are then fitted to the image at that scale, against the particle’s outline, which is never drawn, or against the particle’s height (Supplementary Note 4). The spacings of Fig. 4b are distances between holes, which in the scans are minima of the leveled height. In the models, the spacing at the vertex is measured between the centers of its rings, through their shared edges, and the spacing of the sheet between its nearest holes.

### Relaxation into a map

A map enters the relaxation as one more energy term, minus the log-likelihood of the map given the model’s density, in units of *k*_B_*T*. Each nucleotide contributes a Gaussian whose width combines the resolution of the map with the mass spread of a nucleotide about its center (0.199 nm). The term rewards density at each site and penalizes overlapping sites, so that sites do not pile into density peaks, and it changes no constant of the model. Every quantity in its weight is measured on the map: the resolution from its header, the solvent level, the density scale by least squares, and the noise as the standard deviation of the map that the placed model leaves unexplained, which includes the error of a coarse model. The model is placed by the rigid fit used for comparisons, in the hand of the deposited atomic model where one exists, and the relaxed result is relaxed again with the map term. Each fit was also made into one half-map and scored against the other, which the relaxation never reads. The map–model Fourier shell correlation (FSC) compares a map with one simulated from the all-atom model at the map’s resolution, both within the authors’ mask, and Q-scores follow Pintilie et al. (2020).

### Bending color

Relaxed models are colored by their bending from the design, measured locally so that a region that has bent, kinked or twisted is colored and one that has only moved as a rigid body is not. The bending at a nucleotide is the C1^′^ rms of the nucleotides within 2 nm of it in the design (for an assembly, within the nucleotide’s own copy as placed), after these nucleotides alone are superposed. Nucleotides below 0.25 nm are drawn gray, and the color deepens from peach to dark red up to 1 nm (Fig. 1a). Molecular panels were drawn with UCSF ChimeraX, each model placed by the superposition or image fit by which it is scored.

### Use of AI tools

Claude models (Anthropic), mostly Claude Opus, were used as coding assistants under C.G.’s direction to write code, run analyses, prepare figures and edit the text. The authors checked the results and take responsibility for the content of the paper.

## Data availability

The design and setup of every structure in this paper are distributed with RNAtwine (Code availability), and running a setup with the cited version reproduces its relaxed structure bit for bit. The model of the three-tile 5HT-B sheet relaxed into the mirror image of EMD-13592 is provided as Supplementary Data 1. No experimental data were generated for this study. The structures and maps are available from the Protein Data Bank (7PTL, 7PTK, 7PTQ, 7PTS, 7QDU, 9SD9, 9ZC8, 9ZCC, 7JRR, 7JRT, 7JRS, 8TVZ, 1BJ2, 7EZ0, 1U6B, 3F2Q, 7R6N, 7R6M, 7JQQ, 4V4Q, 1SER, 1S72, 4YBB and 1VY4) and the Electron Microscopy Data Bank (EMD-13592, EMD-24282 to EMD-24285, EMD-25321 and EMD-28669 to EMD-28684). The AFM data are those of the cited studies.

## Code availability

RNAtwine is written in Rust, with a command-line interface and a desktop application, and is released under the MIT license at https://github.com/Biophysical-Engineering-Group/RNAtwine. Every model in this paper was computed with RNAtwine at commit 1f8851a of the repository, or with an earlier build given the same constants, whose relaxations are the same.

## Acknowledgements

We thank Erik Poppleton for many helpful discussions and Alexandre Métivier for testing the software extensively. We also thank Fenja Murken and Laura Lange for their feedback on the software and its usability. This work was funded by the European Union (ERC, ENSYNC, 101076997, to K.G.), by the Deutsche Forschungsgemeinschaft (DFG, German Research Foundation) under Germany’s Excellence Strategy – EXC-3018/1 – 533587280 (Cluster of Excellence SynthImmune) and under CRC 392 and CRC 1638 (to K.G.), and by a research grant from HFSP (Ref.-No: RGP003/2023, https://doi.org/10.52044/HFSP.RGP0032023.pc.gr.168589, to K.G.), the Alfried Krupp Förderpreis (to K.G.) and state funds approved by the State Parliament of Baden-Württemberg for the Innovation Campus Health + Life Science Alliance Heidelberg Mannheim (to K.G.).

## Author contributions

C.G. conceived the project and the algorithm, wrote the RNA bending model, wrote the program and its graphical interface, wrote the paper and made the website. K.G. obtained funding and commented on the writing and direction of the work. Both authors revised the manuscript together.

## Supplementary information

The notes below give the measurements behind each statement of the main text, in full.

## Supplementary Note 1. Model and parameters

This note gives what Methods leaves out: how an imported structure is locked, the constants with the data on which each rests, the calibration, a test of other values of the constants and the limits of the model.

### Import

An import locks the cores of a structure: every unpaired nucleotide that hydrogen bonds or base stacking hold in place is locked together with the nucleotides that hold it, and whatever a stem, a loop or a known motif explains is left to the model. Hydrogen bonds are counted between N and O atoms within 3.5 Å, and stacks between bases whose ring centroids lie within 5.0 Å, with normals within 30^◦^ and a lateral offset of at most 3.0 Å. With each nucleotide treated as a rigid body, the locks are the rigid clusters of this network, and each lock takes whole every unpaired run it touches and the paired nucleotides that flank it. A contact that is neither a hydrogen bond nor a stack locks nothing, so a junction whose helices only touch, such as the three-way junction of the pRNA, stays free to pivot. Two further kinds of region are locked: the nucleotides within 4.5 Å of a bound small molecule, with their pair partners, and crossing pairings of two or more consecutive Watson–Crick pairs that fit no loop class (P14-type).

### Constants

Supplementary Table S1 lists the constants of the model with the data on which each rests. So that a bent helix keeps its rise and register, the bend model distributes a helix’s bend over its steps with weights of period 11 bp and a 2:1 stiff-to-compliant anisotropy. The axis-bend term attaches where a stack is drawn as a regular helix, as in 6HB-C, the 5HT tiles and imported helices, so drawn ROAD stems bend on the network alone. The torsional stiffness of each base-pair step is max(0, *K*^∗^ − *K*_truss_), where *K*^∗^ is the twist constant of the table and *K*_truss_ the stiffness that the truss already gives that step against twist. Across a stack of two helices, *K*^∗^ is replaced by the stack twist stiffness of the interface’s class (Supplementary Fig. S3) and the step rests at its built twist.

The stiffness of the bend-sensitive diagonal is fitted to the same duplex mechanics with the other constants held: the weighted residual is lowest at 8,330 pN nm^−1^, used as 8,300, and at 4,000 pN nm^−1^ or less a relaxed duplex has a twist persistence length of 112–132 nm, above the measured 94–104 nm. The crossover and KL geometries are read from deposited coordinates (Supplementary Table S1), and no constant is fitted to a comparison with a deposit, a map or an AFM image.

### States and assemblies

A ring or dimer of identical copies is solved with the coordinates of copy 0 as its only variables: copy *k* is copy 0 turned *k* · 360^◦^/*n* about the axis of the joins. A dimer starts with the hairpin arm of each half of the joining loop turned 45^◦^ away from the other half. In the search over junction states, states more than three times the lowest energy after the rigid-body stage are abandoned.

### The solver

The network is relaxed with L-BFGS-B (Liu and Nocedal, 1989; Byrd et al., 1995; Zhu et al., 1997; Morales and Nocedal, 2011) and a Moré–Thuente line search (Moré and Thuente, 1994), following the control flow of SciPy’s implementation (Virtanen et al., 2020), under continuations that ramp the stiffnesses from low to full. A preconditioner is needed because the network is stiff along its bonds and nearly free along motions of whole copies: at the minimum of the LZB13 ladder of 23 copies, the softest motion of the whole ladder bends it while each copy moves almost as a rigid body (Supplementary Fig. S1c). This motion is 8.6 × 10^9^ times less stiff than the stiffest motion of the network (5.7 × 10^−4^ against 4.9 × 10^6^ pN nm^−1^). The only softer motions, apart from the six rigid-body motions, swing mainly the unpaired halves of the KLs at the two free ends, most of them a few nucleotides each. Nine of them have slightly negative curvature (down to −3.2 × 10^−3^ pN nm^−1^), a flat region of the energy in which 1 nm along the steepest of them lowers the energy by about 4 × 10^−4^ *k*_B_*T*. The preconditioner is the exact Hessian, assembled from central differences of the gradient taken for one color of a distance-2 coloring of the sites at a time (Curtis et al., 1974; Coleman and Moré, 1984). It is factored as a sparse *LDL*^⊤^ with approximate minimum degree ordering (Amestoy et al., 1996), by the faer library (version 0.24.4), and each pivot is replaced by its magnitude, at least 10^−4^, so that the preconditioner is positive definite and every step descends (Gill and Murray, 1974). Each relaxation runs as plain L-BFGS until 20,000 iterations have passed and the largest gradient component is below 1 pN, and the preconditioner is then built and rebuilt every 200 iterations. Relaxed twice from the same start on one thread, the final relaxation of the ladder comes within 0.01 *k*_B_*T* of its minimum after 19.1 s with the preconditioner and 32.1 s without it (Supplementary Fig. S1a). It meets a stop after 20,612 iterations and 24 s with the preconditioner, and after 291,752 iterations and 226 s without it. The Newton test of Methods reads the decrement *g*^⊤^*P*^−1^*g*/2, which estimates the energy that a relaxation has still to release (Boyd and Vandenberghe, 2004). In the final relaxation of the ladder the decrement exceeds that energy at 574 of the 612 iterates at which the preconditioner is in use, by a median factor of 21, so the stop errs toward running longer. The relaxations behind the figures, tables and text of this paper took seconds to hours each on one or three threads (Supplementary Fig. S1b).

**Table S1.** The constants of the model, with the value of each and the data on which it rests.

| part of the model | constant | value | rests on |
|---|---|---|---|
| helix | backbone step | 2631 pN nm<sup>−1</sup> | mechanics of double-stranded RNA |
|  | strand bending rigidity | 126.62 pN nm<sup>2</sup> | mechanics of double-stranded RNA |
|  | rise per step | 850 pN nm<sup>−1</sup> | mechanics of double-stranded RNA |
|  | twist per step | 1145 pN nm rad<sup>−2</sup> | mechanics of double-stranded RNA |
|  | rise–twist coupling per step | 45 pN rad<sup>−1</sup> | mechanics of double-stranded RNA |
|  | axis-bend scale | 1.13 | persistence length of double-stranded RNA |
|  | axis-bend onset | 2.2° per step | upper edge of the bend per step in relaxed helices |
|  | base-pair rungs | 3.0 × 10<sup>5</sup> pN nm<sup>−1</sup>, times 4 | results unchanged from 1 to 4 times |
|  | bend diagonal | 8300 pN nm<sup>−1</sup> | mechanics of double-stranded RNA (*L<sub>p</sub>*, *S*, *C*, *D*) |
| crossover | crossover span | 0.920 nm | 88 crossovers in five origami deposits |
|  | crossover bend | rest 8.4°, 121.3 pN nm rad<sup>−2</sup> | 36 (rest) and 88 records, origami deposits |
|  | rotation | rest 12.2°, 23 pN nm rad<sup>−2</sup> | 32 records in five origami deposits |
|  | roll | 22.3 pN nm rad<sup>−2</sup> | 46 records in five origami deposits |
| stack of two helices | stack twist | 199, 141, 65 pN nm rad<sup>−2</sup>, by class | 79 stacked interfaces of ribosomal RNA |
|  | softening at a strand end | 0.1 of the strand rigidity | TO1-2 antiprism; deposit comparisons un-changed from 0.05 to 1 |
| kissing loop | KL templates | 20 sites (180KL), 18 sites (120KL) | deposited loops (7PTQ, 8TVZ, 1BJ2) |
|  | clasp stems, crossover restraints | 1% of full | an open clasp is held loosely, as in the young conformer of 6HB-C (7PTK) |
| sterics | helix radius | 1.00 nm | half-width of the A-form helix |
|  | closest approach of two sites | 0.28 nm | closest approach in 36 imported deposits |

The form of each term, and the constants that only keep the solve stable, are given in the repository documentation (docs/physics.md and docs/term\_reference.md).

**Figure S1.**
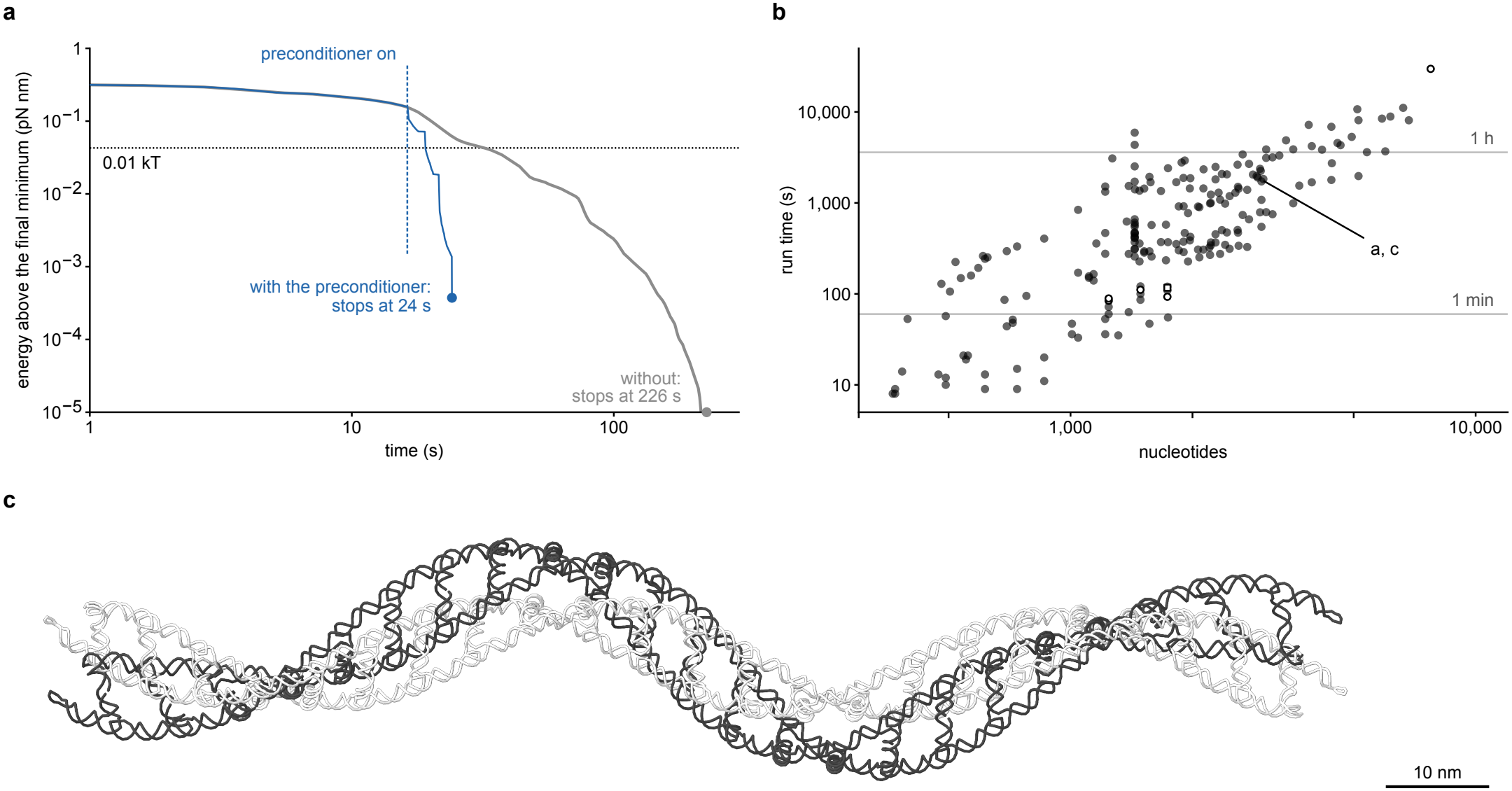
The preconditioner makes long assemblies fast to relax. **a**, The final relaxation of the LZB13 ladder of 23 copies (Supplementary Fig. S8b), run twice from the same start on one thread, with the preconditioner (blue) and without it (gray; the same code built with a switch that turns the preconditioner off). The curves coincide until the preconditioner is switched on, after 20,000 iterations (16.3 s). With it the run stops after 20,612 steps (24 s), 3.7 × 10^−4^ pN nm above the final minimum; without it, after 291,752 steps (226 s), 14 times as many, at the minimum itself (dot on the axis). Dotted line, 0.01 *k*_B_*T*. **b**, Run time against nucleotides for the 206 relaxations behind the figures, tables and text of this paper, each on one or three threads of a shared 18-core machine (gray lines, 1 min and 1 h). Open circles, the five that stall; open square, the one that ends abnormally (Supplementary Note 1); a, c, the LZB13 ladder, whose time covers its 14 starts. The times in **a** and **b** were taken while the machine ran other jobs. **c**, The softest motion of the whole ladder at the final minimum of **a**, drawn as the rigid-body part of each copy’s displacement (amplitude-weighted rigid fraction 0.98, per copy 0.90–1.00): light gray, the minimum; dark gray, the ladder moved by it, no nucleotide by more than 8 nm; 1.25 mm per nm (10-nm bar). The ladder bends, and this motion is 8.6 × 10^9^ times less stiff than the stiffest motion of the network, which is why the run without the preconditioner is slow.

### Minimization

A relaxation that passes the gradient test of Methods is labeled converged, one that passes the Newton-decrement test converged_newton, and any other stalled, when the energy stops falling first, iteration_cap, settled, when its shape no longer changes, or abnormal, when a line search fails. A stalled final relaxation is restarted from its end with every site displaced by 0.03 nm, up to three times, and a restart is kept only if it improves the result. A relaxation that still stalls with a large Newton decrement is a result: it marks a structure in which the restraints cannot all be met. The figure run holds 304 jobs: 10 exports, 37 short-chain jobs, which print no label, three open chains of a ring scan that were not run because the ring they start from stays mirrored, and 254 relaxations, of which 122 end converged, 123 converged_newton, 7 stalled, 2 abnormal and none at its iteration cap. The stalled ones are the ZigZag-B-2X chain of eight and six starts of pairs of pRNA rings joined foot to foot, all with Newton decrements of 0.003 *k*_B_*T* or less but the gradient above its stop. Only the chain is shown, marked (Supplementary Fig. S8a); the pair of rings of seven in Supplementary Fig. S8c is drawn from its flat start, which converges. The two abnormal relaxations end after a failed line search with every KL formed and no hard clash: the alphaKL strip of 16 copies, with a Newton decrement of 0.13 *k*_B_*T*, and the bend start of the pair of pRNA rings of seven, with 0.39 *k*_B_*T*; neither is drawn.

### Calibration

The rise stiffness, the rise–twist coupling and the axis-bend scale are fitted by linear-response least squares on the drawn duplex at four lengths, together with a uniform twist stiffness in whose place the model uses the per-step complement. The targets are the magnetic-tweezers values of Lipfert et al. (2014) and the persistence length of double-stranded RNA, each weighted by the inverse half-width of its experimental range (Supplementary Fig. S2g). *K*^∗^ is then fitted to the measured twist persistence length with the other constants fixed, and the moduli are checked on 28 duplexes at 298 K.

### Other values of the constants

We repeated nine of the comparisons of Supplementary Table S3 with other values of the constants (Supplementary Table S2), and for those of the helix we also relaxed duplexes of 40, 60 and 100 bp. Between factors of 1 and 4 on the base-pair rungs, the duplexes stay within the measured ranges and no comparison moves by more than 0.011 nm. At factors of 0.25 and 4 the 3H-4DT ring of four is the lowest and that of five next, at most 0.4 *k*_B_*T* per tile above it. The crossover restraints on a clasp’s stems act at 1% of full stiffness: at 0.1% the comparisons are the same to within 0.05 nm, and at 10% the young conformer relaxes 2.16 nm from 7PTK, against 0.66 nm. Halved, doubled or turned off, the onset of the axis-bend stiffening at 2.2^◦^ per step keeps the mean distance to the nine deposits within 0.03 nm while single comparisons move by up to 0.21 nm, and in relaxed models 2.2^◦^ lies near the 95th percentile of the bend per step. The bend that this term reads cannot be measured in deposited structures, because it responds to the tilt of each base pair along the helix axis: in 32 X-ray RNA duplexes at 1.6 Å or better it reads 52^◦^ per step in the median, against 0.8^◦^ in relaxed helices. Between 0.05 and 1 of the strand rigidity, the softening where a strand ends in a stack moves no comparison by more than 0.004 nm.

### Limits

RNAtwine has no thermal sampling, no entropy, no electrostatics or bound ions and no surface, so it cannot say how a structure changes with salt, magnesium, temperature or adsorption, or how often each state forms. Because the distances and unsigned angles of the bonded network are the same in a helix and in its mirror image, a relaxation under strain can carry a stacked helix step through flat into its mirror image. Every run reports such steps, and a model that has them is relaxed once more from its exported all-atom structure. Of the 304 jobs of the figure run, 14 ended with mirrored steps, and five of these were free of them after the second relaxation. The other nine end strained, and the strain shows in their bending from the design: a folded RNA relieves such strain in ways that a network with one site per nucleotide cannot follow, so these models mark strain rather than predict a shape. Where another start ends free of mirrored steps, that start is drawn; otherwise the model is shown as it ended and marked (Supplementary Fig. S8a). The search over starting placements is not exhaustive: for seven of the 18 dimers built for 6HB-C, none of which is observed, the three starts end more than 10 pN nm apart, by up to 941 pN nm, so their energies are upper bounds. A few nucleotides can move without changing the energy: relaxed again with the crossover rotation of the folding stages at full stiffness, six structures end within 0.006 pN nm (0.001 *k*_B_*T*) of the same energy but differ at single nucleotides by up to 0.59 nm. Their C1^′^ rms to the deposits changes by at most 0.0009 nm, and differences between models below 0.01 nm are not interpreted.

### Supplementary Note 2. The states of 6HB-C

#### The search

The search starts from the design alone, and the deposits are used only to score the states afterwards. The monomer is relaxed with the clasp, loop 1, in each of its two isomers. Each of the five loops is then made the join of a dimer, with the clasp and the joining loop each in either isomer, which gives two monomers and 18 dimers. Each dimer is started from the three facing placements and solved in every stacking state of the four-way junctions next to its join, as drawn and with each pivot, alone and in combination (Methods). In the dimers through loops 2, 3 and 4 no junction carries a joined site, so none is searched. All 20 relaxations converge with every loop formed and no hard clashes, a monomer in under a minute and a dimer in minutes to an hour or two on one core; one, through loop 5 in its other isomer with the clasp young, needed a second relaxation to clear four mirrored steps (Supplementary Note 1). Two runs that differ only in the isomer of the joining loop are counted as one state when they end within 1 k_B_T per copy and 0.1 nm C1′ rms of each other. By this rule the two isomers of loop 5 are one state with the clasp mature, and every other pair is two, which leaves 19 states (Supplementary Fig. S4).

**Figure S2.**
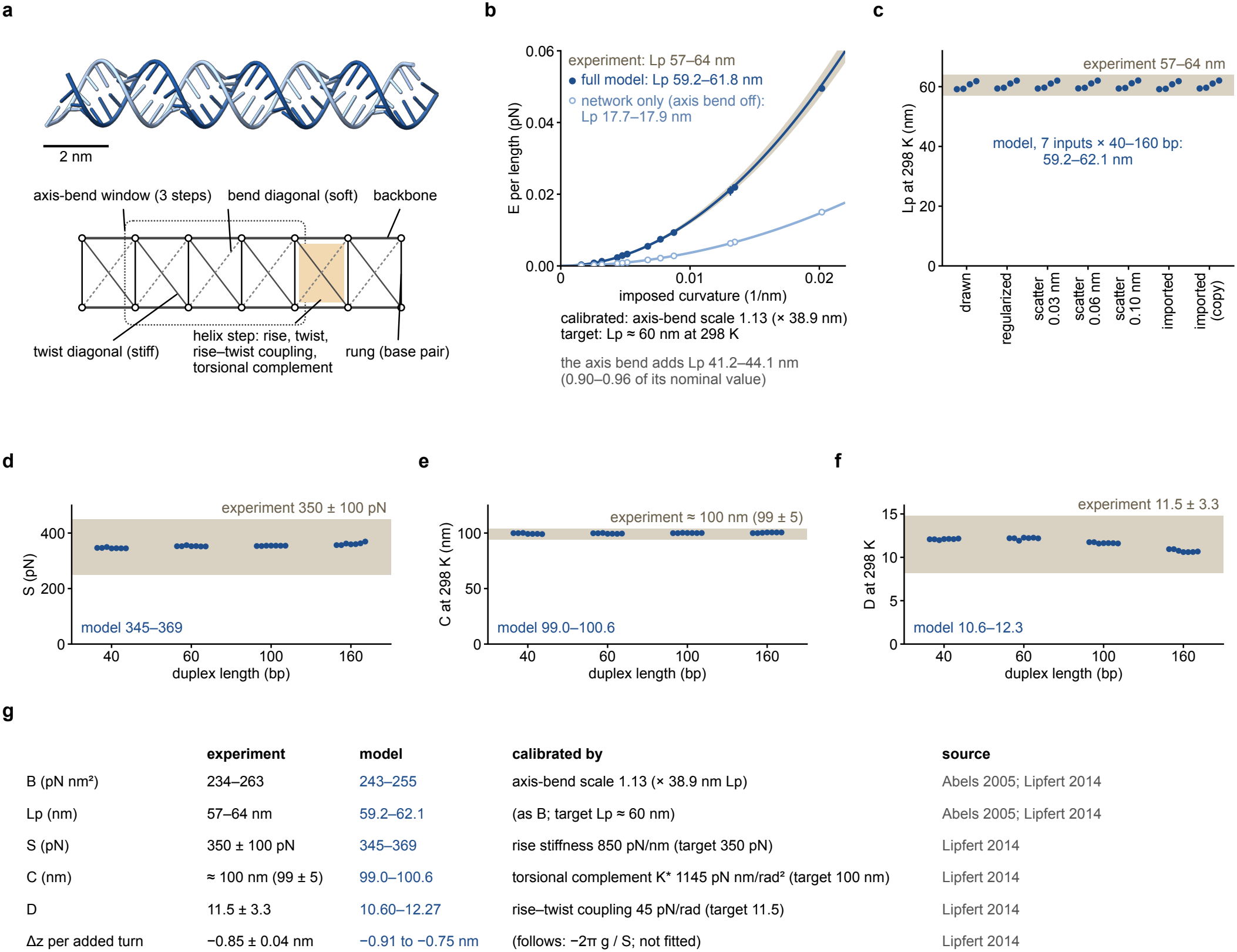
Calibration of the duplex model against single-molecule mechanics of double-stranded RNA. **a**, A 40-bp duplex relaxed by the released program, which leaves it as drawn because the drawn duplex is the rest state, and the network that represents it, with its terms labeled. Each base-pair step carries two diagonals: the stiff twist diagonal from each nucleotide to the partner of the next (solid) and the soft bend diagonal from the next nucleotide to the partner of the first (dashed), whose stiffness, 8,300 pN nm^−1^, is fitted to the same single-molecule measurements as the constants in **g** (Methods). Imported helices are rebuilt as ideal A-form before the network is built. **b**, Energy per length of 40-, 60-, 100- and 160-bp duplexes bent end to end by 4, 8 and 12^◦^ (mean of four bend directions; bars, minimum and maximum), for the full model and for the network alone, with the rod line *Bκ*^2^/2 of each, against the measured persistence length (band, *L_p_* 57–64 nm; Abels et al., 2005; Lipfert et al., 2014). The network alone reaches about a third of the measured *L_p_*, and the axis-bend term brings it into the band. **c**, *L_p_* at the four lengths for seven inputs, the duplex as drawn, regularized, with random coordinate scatter and imported, all of which fall in the measured band. **d**–**f**, Stretch modulus *S* (d), twist persistence length *C* (e) and twist–stretch coupling *D* (f) of the same 28 duplexes, all within the magnetic-tweezers ranges of Lipfert et al. (2014) (bands). **g**, Model against single-molecule measurements of double-stranded RNA, and the constant calibrated to each; the length change per added turn, Δ*z*, is not fitted. The model ranges cover the seven inputs at 40, 60, 100 and 160 bp, all converged; *L_p_*, *C* and *D* are at 298 K (*k*_B_*T* = 4.11 pN nm), each modulus is fitted once, *L_p_* = *B*/*k*_B_*T* and *D* = *g*/*k*_B_*T*, and *B* and *S* do not depend on temperature.

**Table S2.** Dependence of the comparisons with deposited structures on the constants of the model. Distance of the relaxed model from each deposit (nm), measured as in Supplementary Table S3 (9ZCC by shape, for the dimer joined through the clasp as drawn), for the model and for other values of its constants. Mean difference: the mean change in distance over the nine comparisons, from the model. Closer and farther: the number of comparisons that change by more than 0.01 nm, below which a difference follows the path of the relaxation and not the constants (Limits, below). The loop-5 dimer is one model, compared with both 9SD9 and 9ZC8. Every relaxation converged and none ended with a mirrored helix step.

|  | 7PTL | 7PTK | 7PTQ | 7PTS | EMD-13592 | 7QDU | 9SD9 | 9ZC8 | 9ZCC | mean difference | closer | farther |
|---|---|---|---|---|---|---|---|---|---|---|---|---|
| the model: all crossover constants from the deposits<sup>*a*</sup> | 0.69 | 0.66 | 0.92 | 0.89 | 0.21 | 0.61 | 1.66 | 1.53 | 1.06 | – | – | – |
| stiffer crossover restraints<sup>*b*</sup> | 0.82 | 0.69 | 1.08 | 0.84 | 0.20 | 0.67 | 1.61 | 1.73 | 0.83 | +0.026 | 4 | 5 |
| *one change to the model*<sup>*c*</sup> |  |  |  |  |  |  |  |  |  |  |  |  |
| roll at the stiffer value (70 pN nm rad<sup>−2</sup>) | 0.87 | 0.67 | 0.91 | 0.88 | 0.21 | 0.62 | 1.69 | 1.55 | 1.04 | +0.023 | 1 | 4 |
| rotation rest at the drawn angle | 0.69 | 0.66 | 0.90 | 0.91 | 0.21 | 0.60 | 1.68 | 1.50 | 1.09 | +0.000 | 3 | 3 |
| final crossover stage off | 0.71 | 0.67 | 0.90 | 0.92 | 0.21 | 0.59 | 1.69 | 1.47 | 1.05 | −0.001 | 4 | 3 |
| roll at full stiffness (1400 pN nm rad<sup>−2</sup>) | 0.85 | 0.83 | 0.90 | 0.88 | 0.20 | 0.64 | 1.79 | 1.65 | 1.08 | +0.066 | 2 | 6 |
| rotation during folding at full stiffness (248 pN nm rad<sup>−2</sup>)<sup>*d*</sup> | 0.69 | 0.66 | 0.92 | 0.89 | 0.21 | 0.61 | 1.66 | 1.53 | 1.09 | +0.003 | 0 | 1 |
| roll and rotation during folding at full stiffness | 0.85 | 0.75 | 0.90 | 0.89 | 0.19 | 0.65 | 1.79 | 1.65 | 1.09 | +0.058 | 2 | 6 |
| the same, with the final crossover stage off | 0.87 | 0.75 | 0.91 | 0.98 | 0.19 | 0.62 | 1.82 | 1.60 | 0.96 | +0.051 | 3 | 5 |
| bend diagonal at 919 pN nm<sup>−1</sup> | 0.64 | 0.65 | 0.91 | 1.05 | 0.20 | 0.59 | 1.66 | 1.50 | 1.06 | +0.004 | 4 | 1 |
| bend diagonal at 2,000 | 0.65 | 0.74 | 0.90 | 1.06 | 0.20 | 0.60 | 1.66 | 1.53 | 1.07 | +0.020 | 3 | 2 |
| bend diagonal at 4,000 | 0.67 | 0.75 | 0.91 | 1.07 | 0.20 | 0.60 | 1.66 | 1.53 | 1.07 | +0.026 | 3 | 3 |
| bend diagonal at 16,000 | 0.84 | 0.68 | 0.93 | 0.89 | 0.21 | 0.62 | 1.67 | 1.54 | 1.07 | +0.023 | 0 | 3 |
| base-pair rungs times 0.25 | 0.68 | 0.67 | 0.92 | 0.89 | 0.20 | 0.61 | 1.67 | 1.53 | 1.08 | +0.002 | 1 | 1 |
| base-pair rungs times 1 | 0.69 | 0.66 | 0.92 | 0.89 | 0.21 | 0.61 | 1.66 | 1.53 | 1.06 | +0.001 | 0 | 0 |
| base-pair rungs times 2 | 0.69 | 0.67 | 0.92 | 0.89 | 0.21 | 0.61 | 1.67 | 1.53 | 1.06 | +0.002 | 0 | 1 |
| base-pair rungs times 8 | 0.79 | 0.67 | 0.92 | 1.08 | 0.21 | 0.61 | 1.67 | 1.54 | 1.06 | +0.034 | 0 | 2 |
| clasp-stem restraints at 0.001 | 0.70 | 0.67 | 0.92 | 0.89 | 0.21 | 0.61 | 1.64 | 1.48 | 1.06 | −0.007 | 2 | 1 |
| clasp-stem restraints at 0.1 | 0.68 | 2.16 | 0.92 | 0.89 | 0.21 | 0.61 | 1.70 | 1.64 | 1.06 | +0.18 | 0 | 3 |
| clasp-stem restraints at 1 (full) | 0.82 | 2.20 | 0.92 | 0.89 | 0.21 | 0.61 | 1.73 | 1.89 | 1.06 | +0.23 | 0 | 4 |
| axis-bend onset 1.1° per step | 0.80 | 0.74 | 0.84 | 1.09 | 0.19 | 0.61 | 1.61 | 1.56 | 1.04 | +0.028 | 4 | 4 |
| axis-bend onset 4.4° per step | 0.74 | 0.67 | 0.97 | 0.88 | 0.21 | 0.61 | 1.69 | 1.52 | 1.05 | +0.012 | 2 | 3 |
| axis-bend onset off | 0.74 | 0.75 | 0.99 | 0.89 | 0.20 | 0.61 | 1.69 | 1.51 | 1.02 | +0.019 | 2 | 4 |
| strand-end softening 0.05 | 0.69 | 0.67 | 0.92 | 0.89 | 0.21 | 0.61 | 1.66 | 1.54 | 1.06 | +0.000 | 0 | 0 |
| strand-end softening 0.2 | 0.69 | 0.66 | 0.92 | 0.89 | 0.21 | 0.61 | 1.66 | 1.53 | 1.06 | +0.000 | 0 | 0 |
| strand-end softening 0.5 | 0.69 | 0.66 | 0.92 | 0.89 | 0.21 | 0.61 | 1.67 | 1.53 | 1.06 | +0.000 | 0 | 0 |
| strand-end softening 1 (off) | 0.69 | 0.66 | 0.92 | 0.89 | 0.21 | 0.61 | 1.66 | 1.53 | 1.06 | +0.000 | 0 | 0 |

<sup>a</sup> Crossover bend 121 pN nm rad<sup>−2</sup> about 8.4°, rotation 23 pN nm rad<sup>−2</sup> about a rest 12.2° beyond the drawn angle, roll 22 pN nm rad<sup>−2</sup> (Supplementary Table S1).
<sup>b</sup> Crossover bend 1000 pN nm rad<sup>−2</sup> about 8.4°, rotation 372 pN nm rad<sup>−2</sup> about a rest 16° beyond the drawn angle, roll 70 pN nm rad<sup>−2</sup>.
<sup>c</sup> Each row changes only what it names in the model of the first row.
<sup>d</sup> The six single structures and the loop-5 dimer end at the model’s energy to 0.006 pN nm, and the clasp dimer ends 0.060 pN nm higher.

**Figure S3.**
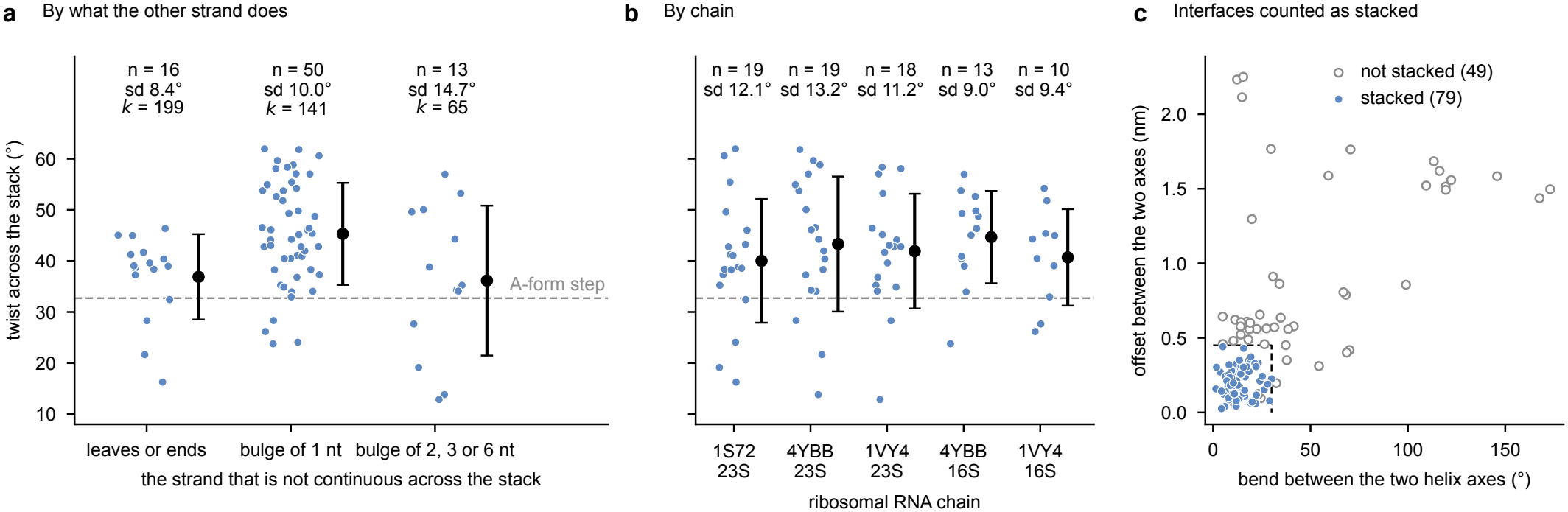
Twist across stacks of two helices in ribosomal RNA. Where one strand passes straight from one helix into the next in five ribosomal RNA chains (the 23S RNA of PDB 1S72, 4YBB and 1VY4 and the 16S RNA of 4YBB and 1VY4; Klein et al., 2004; Noeske et al., 2015; Polikanov et al., 2014), the twist across the stack is read between frames fitted to the two base pairs on either side of it. **a**, The twist at the 79 stacked interfaces, by what the strand that is not continuous does there (black, mean ± s.d.; dashed, an A-form step). The model gives the twist of such a step the stiffness *k* of its class (in pN nm rad^−2^), against 1145 for a step inside a duplex; each spread is taken between interfaces, so each *k* is a lower bound. **b**, The same interfaces by chain; the three 23S chains are homologous, as are the two 16S chains, so the interfaces are not independent. **c**, Of the 128 interfaces found, the 79 counted as stacked have helix axes that bend by at most 30^◦^ and are offset by at most 0.45 nm (dashed) and a rise over two steps of 0.35–0.85 nm.

#### The two conformers

The young and mature deposits differ by 1.56 nm C1^′^ rms, mostly around the clasp. Each relaxed monomer (188.84 pN nm with the clasp mature, 322.26 pN nm with it young) is closer to its own deposit than to the other, and closer to it than the two deposits are to each other (Supplementary Fig. S4c).

#### The dimer through loop 5

Joined through loop 5, the two copies relax from all three facing placements to the same energy (258.17 pN nm to within 10^−4^ pN nm). Each copy of 9SD9 resembles the young conformer overall (1.72 nm from 7PTK, 2.10 nm from 7PTL), but its clasp is closed in the mature isomer. Over the two clasp loops and 20 nucleotides on either side of each (nucleotides 10–55 and 502–547), the relaxed dimer lies 0.56 nm from 9SD9 with the clasp mature and 1.06 nm with it young. Of the nine junction states of this dimer, the lowest has junction J10 switched to its other stacking partners, the one switch that per-step stacking in 9SD9 also shows. The drawn state relaxes to 432.49 pN nm, and the state with the other arm’s junction pivoted instead to 371.64 pN nm. Because the two pivots of J10 relax to the same energy, the model picks the junction but not the pivot.

#### The dimer through the clasp

Because the deposit 9ZCC (12.2 Å; Yadav et al., 2026) is of the twist-corrected design, the model is compared with it by shape (Supplementary Note 3). The relaxed dimer, with the clasp as drawn, lies 1.06 nm from 9ZCC, and its copies have the spacing and nearly the angle of the deposit, measured between the centroids and between the long axes of each copy’s C1^′^ atoms. The copies as placed, cut from the drawn tile and not yet joined, lie 0.89 nm from 9ZCC, and the two distances differ by less than a fifth of the map’s resolution. At this resolution the shape distance does not identify the join: the dimer through loop 4 with the clasp mature and loop 4 as drawn lies 1.064 nm from 9ZCC, against 1.061 nm for the clasp dimer. The energy separates the two joins: the clasp dimer lies 4.8 *k*_B_*T* per copy below the mature monomer, and every dimer through loop 4 lies 5.6 *k*_B_*T* or more above it (Supplementary Fig. S4a).

### Transcription order

The wait between the transcription of a loop’s two halves is longest for the clasp (492 nt) and loop 5 (264 nt), the two loops that join the deposited dimers. It is 66, 132 and 198 nt for loops 2, 3 and 4 (Supplementary Fig. S4b).

### Chemical modification and the J10 stack

The three dimer structures were solved from chemically modified RNA, and modification shifts the outcome without changing the secondary structure: transcribed with 5-methylcytidine, 77% of the size-exclusion peak area of 6HB-C is dimer, against 22% for unmodified RNA (Yadav et al., 2026). Yadav et al. (2026) attribute the shift to stronger base stacking, which holds junction J10 in an alternative stack that lets loop 5 pair between copies, and Kristoffersen et al. (2026) trace the 2^′^-fluoro dimer to an intramolecular KL that fails to form. We propose that the pairing energies drive the shift: stronger base stacking makes each KL bind more tightly without changing its geometry, and so changes which loops close first and which remain open to pair with another copy. The model supports this view without excluding the others: it contains no modification chemistry, yet the alternative J10 stack appears in its loop-5 dimer from the mechanics of the joined structure alone.

### Supplementary Note 3. Benchmarks and a structure predictor

#### How models are compared with deposits and maps

The two measures are those of Methods, the C1^′^ rms after superposition and the mean C1^′^-to-density distance, and for dimers and trimers the copy order with the lower rms is used. The duplexes of the map EMD-13592 are left-handed as deposited, so every comparison uses its mirror image, whose twist has the sense of the atomic model of the parent tile (7PTS). The model is fitted to the thresholded density by iterative closest point (Besl and McKay, 1992). The dimer through the clasp, a different design from its deposit 9ZCC, is compared by shape: the two barrels are aligned, and the distance is the mean from each C1^′^ atom to the nearest deposited one. Sheet twist is the rate at which a tile’s cross-section rolls along its long axis, measured slab by slab in a right-handed frame.

### Deposited structures

Four cryo-EM structures have a design of identical sequence that matches them residue for residue (McRae et al., 2023), and the design of a fifth, the twist-corrected tile 5HT-A-TC, was built from its published blueprint with ROAD RNAbuild (Supplementary Table S3). The gain comes from the direction of the moves, not from their size. Moving each nucleotide of the design as far as relaxation moved it, but in a random direction, gives 1.40–2.28 nm for the two bundle conformers and 5HT-B (500 draws each), and the relaxed models are closer than these controls by 30–37 standard deviations. 5HT-A gains least: its deposit twists along its length in the opposite sense to 5HT-B, and the relaxed tile takes the sense of 5HT-B (−0.4^◦^/nm). The single 5HT-B tile twists as the sheet does, at about two thirds of the rate of its deposit (−2.0^◦^/nm relaxed; −3.1^◦^/nm in 7PTS).

**Figure S4.**
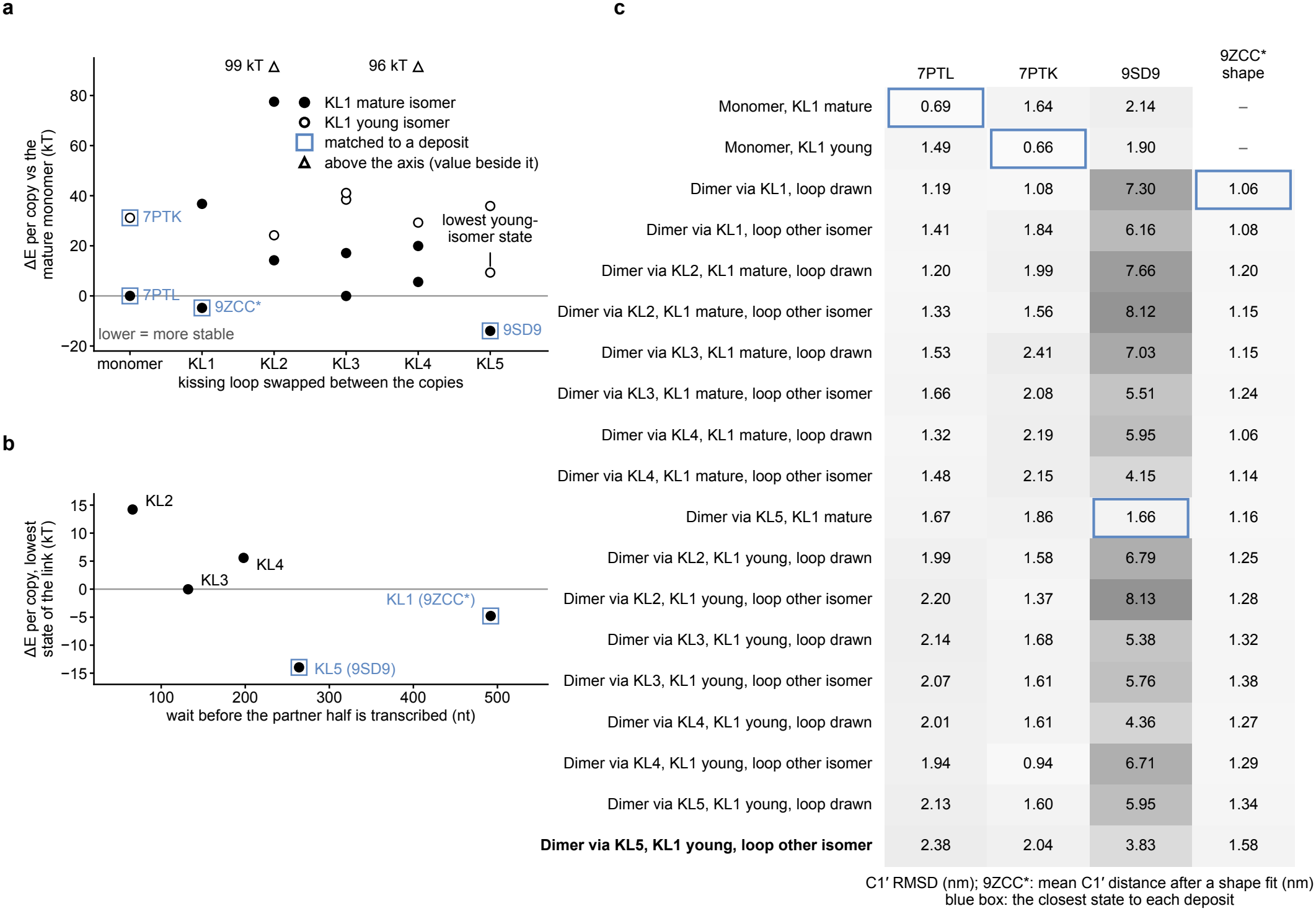
The 19 states of 6HB-C and the deposits. **a**, Energy per copy of every state relative to the mature monomer (Δ*E*; *k*_B_*T* = 4.28 pN nm), by the loop swapped between the copies (monomers at left), with the clasp (KL1) in its mature or young isomer; the state matched to each deposit is boxed and labeled in blue. The two joining loops seen by cryo-EM, loop 5 and the clasp, give the two lowest dimers. Two states lie off scale, both with the clasp young and the joining loop in its other isomer: the dimer through loop 4 at +96 *k*_B_*T* and the dimer through loop 2 at +99 *k*_B_*T*. **b**, The lowest state of each joining loop against the wait between the transcription of the loop’s two halves, in nucleotides: the two joining loops seen by cryo-EM, the clasp (9ZCC) and loop 5 (9SD9), are the lowest in energy and the last to pair. **c**, The distance of every state from each deposit: C1^′^ rms per copy from the monomers 7PTL and 7PTK, C1^′^ rms of the dimer from 9SD9, and, for 9ZCC, of the twist-corrected design, the mean C1^′^ distance after a shape fit (9ZCC^∗^); blue boxes, the closest state to each deposit, which for every deposit is the state matched to it in **a**.

**Figure S5.**
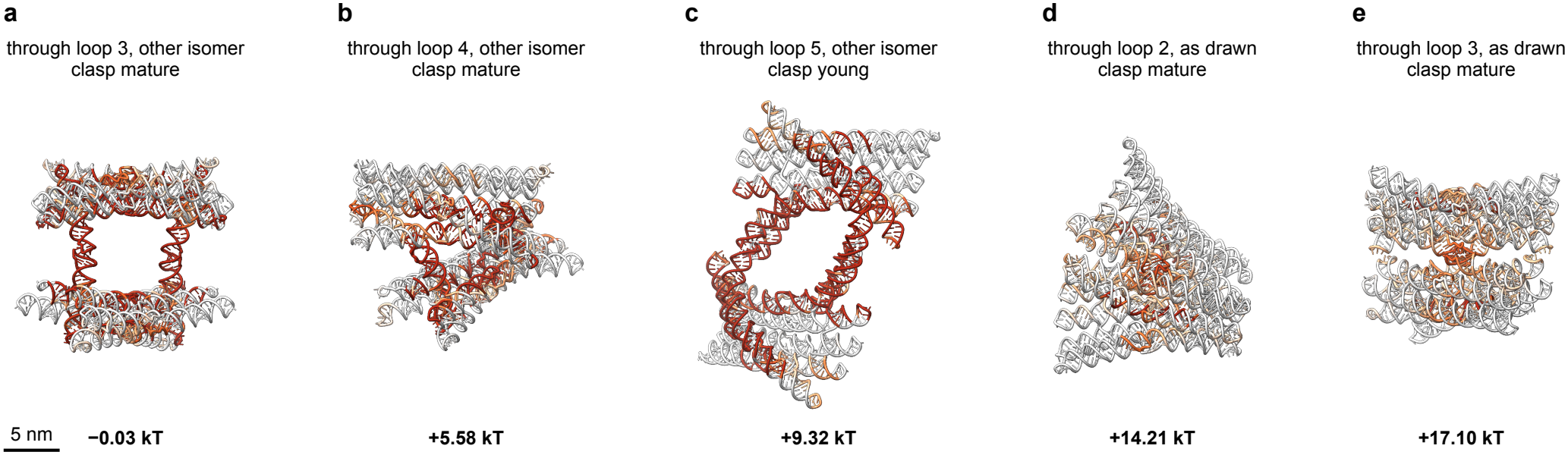
Five further predicted dimers of 6HB-C. The five lowest states that are not the closest state to any deposit, in order of energy, drawn as in Fig. 2d, each copy colored by its bending from the design, at 1.25 mm per nm (5-nm bar); the third, **c**, is the lowest state with the clasp young. Each is seen onto the face of the bundle that carries the clasp, except **a** and **e**, turned 90^◦^ about the helix axes because their copies would hide each other. Above each, the loop that joins the copies, its isomer and the clasp state; below, Δ*E* per copy against the mature monomer (Supplementary Fig. S4).

**Table S3.** RNAtwine against deposited structures. C1^′^ rms after superposition unless noted; bold where relaxation moves the model closer to the deposit.

| structure | deposit | resolution (Å) | as designed (nm) | relaxed (nm) |
|---|---|---|---|---|
| 6HB-C, mature | 7PTL | 4.90 | 1.13 | **0.69** |
| 6HB-C, young (other clasp isomer) | 7PTK | 5.18 | 1.67 | **0.66** |
| 5HT-A tile | 7PTQ | 4.08 | 1.13 | **0.92** |
| 5HT-B tile | 7PTS | 5.71 | 1.51 | **0.89** |
| 5HT-B three-tile sheet<sup>*a*</sup> | EMD-13592 | 6.5 | 0.53 | **0.21** |
| 5HT-A-TC tile (twist-corrected) | 7QDU | 5.14 | 0.92 | **0.61** |
| 6HB-C, mature, one particle<sup>*d*</sup> | EMD-25321 | – | 1.10 | **0.74** |
| 6HB-C type-1 dimer, 2′-fluoro | 9SD9 | 9.6 | 5.03<sup>*b*</sup> | **1.66** |
| 6HB-C type-1 dimer, 5-methylcytidine | 9ZC8 | 12.1 | 5.69<sup>*b*</sup> | **1.53** |
| 6HB-C type-2 dimer, by shape<sup>*c*</sup> | 9ZCC | 12.2 | 0.89<sup>*b*</sup> | 1.06 |
| PLM dimer, crystal | 7JRR | 2.16 | 0.48<sup>*b*</sup> | **0.34** |
| BRC bracelet dimer, crystal | 7JRT | 3.07 | 3.55<sup>*b*</sup> | **1.60** |
| DCG dimer cage, crystal<sup>*e*</sup> | 7JRS | 3.21 | 6.22<sup>*b*</sup> | **1.21** |

<sup>a</sup> Mean C1′-to-density distance, against the mirrored map.
<sup>b</sup> Copies as placed before relaxation, cut from the drawn tile and not yet joined. The two deposits of the dimer through loop 5 lie 1.58 nm from each other.
<sup>c</sup> 9ZCC carries 1-methyl-pseudouridine and is of the twist-corrected design; mean distance after alignment of the barrels.
<sup>d</sup> Particle 17 of the individual-particle cryo-ET set of Liu et al. (2024) (EMD-25321), the nearest of 120 to the relaxed model (particle 19 lies 0.016 nm farther); the reference is the authors’ model fitted to that particle’s map.
<sup>e</sup> The drawn tile has no T-junction template; the relaxed dimer converged with 10 of its 72 stacked steps left-handed (Supplementary Fig. S6).

### Crystal structures of designed homo-oligomers

Liu et al. (2021) crystallized three designed tiles as the dimers they formed, and we drew each tile from its design with ROAD RNAbuild and relaxed it as that dimer and as the other assemblies its loops allow (Supplementary Fig. S6; Supplementary Table S3). The 51-nt tile PLM joins into a flat dimer through two 120KLs: relaxed from its design, the dimer lies 0.34 nm from its 2.16-Å crystal structure (7JRR; 0.48 nm as placed), and it is the lowest of the rings the tile can close, 1.0 *k*_B_*T* per copy below the trimer and 2.0 *k*_B_*T* below the tetramer. The tile BRC, of the same family as CZB12b11, was designed to close a tetrameric cage through two bKLs and crystallized instead as a bracelet, a dimer in which one bKL closes within each tile (7JRT). In the model four of its states lie within 4.0 *k*_B_*T* per copy of each other (the designed tetramer, the bracelet, the bracelet with the other bKL closed in the tile, and a hexamer), whereas the tetramer of CZB12b11 lies 42 *k*_B_*T* per copy below its next state; both tetramers were relaxed from copies not spread apart first, as the CZB12b11 setups are. This agrees with the single product seen for CZB12b11 and the competing ones seen for BRC, but the model does not reproduce which bKL closes within the tile. The relaxed bracelet lies 1.60 nm from 7JRT, and 0.93–1.10 nm when relaxed from the crystal’s own coordinates, because the bKL template from 8TVZ opens the branch between its helices to 73–85^◦^, against 45–47^◦^ in this 3.07-Å structure, and the bKL that closes within the tile takes the 180KL template. The third tile, DCG (7JRS), joins through a T-junction, for which the model has no template: relaxed from the drawn tile, the dimer cage lies 1.21 nm from its crystal structure with 10 of its 72 stacked steps left-handed, and from the crystal’s own tile it lies 0.63 nm; the first relaxation converges and the second stalls. OpenFold3 is not run on these three, because they were released in September 2021, before its training data end.

### A sequence-only predictor: OpenFold3

We ran OpenFold3 (The OpenFold3 Team, 2026), an open reproduction of AlphaFold 3 (Abramson et al., 2024), on every structure in this paper that has a deposit of the same sequence released after its training data (seed 42; Supplementary Fig. S7). RNAtwine is given the design and OpenFold3 only the sequence, so the comparison asks which comes closer to the deposit. Its PDB training data end on 30 September 2021, and the deposits were released from October 2022 to June 2026. On the measure of each panel, RNAtwine’s model is the closer to the experiment for all seven structures, by a factor of 1.7 to 3.7, and it remains the closer against the best of OpenFold3’s five samples (Supplementary Table S4). The mature and young conformers of 6HB-C share one sequence, and all five samples lie closer to the young one. Given two copies of 6HB-C, OpenFold3 ranks first a dimer whose copies pair through loops 1 and 4, where the copies of 9SD9 swap loop 5. The three-tile sheet is scored from both sides, so that density a model leaves empty counts as well as model outside the density. The distance is the mean of two averages: from the model’s C1^′^ sites to the density, and from the density to the nearest C1^′^ site. OpenFold3’s sheet is 22 nm long, against 32 nm for the map and 34 nm for RNAtwine, and leaves 46% of the map’s density without a model atom within 0.5 nm, against 20% for RNAtwine. The gain is in how the helices are arranged, not in the helices, which score alike without superposition (C1^′^ lDDT 0.68–0.73 against 0.64–0.73), and OpenFold3 forms more of the deposits’ base pairs: 94–97% have an N1–N3 distance within 3.5 Å, against 72–78% for RNAtwine.

### Supplementary Note 4. Assemblies against AFM and cryo-EM

#### Images, scales and placement

The comparisons with AFM are made by eye, on the shape and size of the particles, and the measurements that exist are the ring diameters (Supplementary Table S5) and the two spacings printed in Fig. 4b. The ROAD scans (Geary et al., 2021) were taken on an open-loop scanner without a calibration grating, so their lateral scale is nominal: views of one ring at different zooms differ by up to 9% in diameter. The alphaKL scans (Geary et al., 2026) were taken on a scanner with closed-loop xy. The pRNA insets of Shu et al. (2013) have neither a scale bar nor a calibrated field image, and their scale is estimated from the field image (0.86–1.22 times the located scale over the 12 insets that can be located).

**Figure S6.**
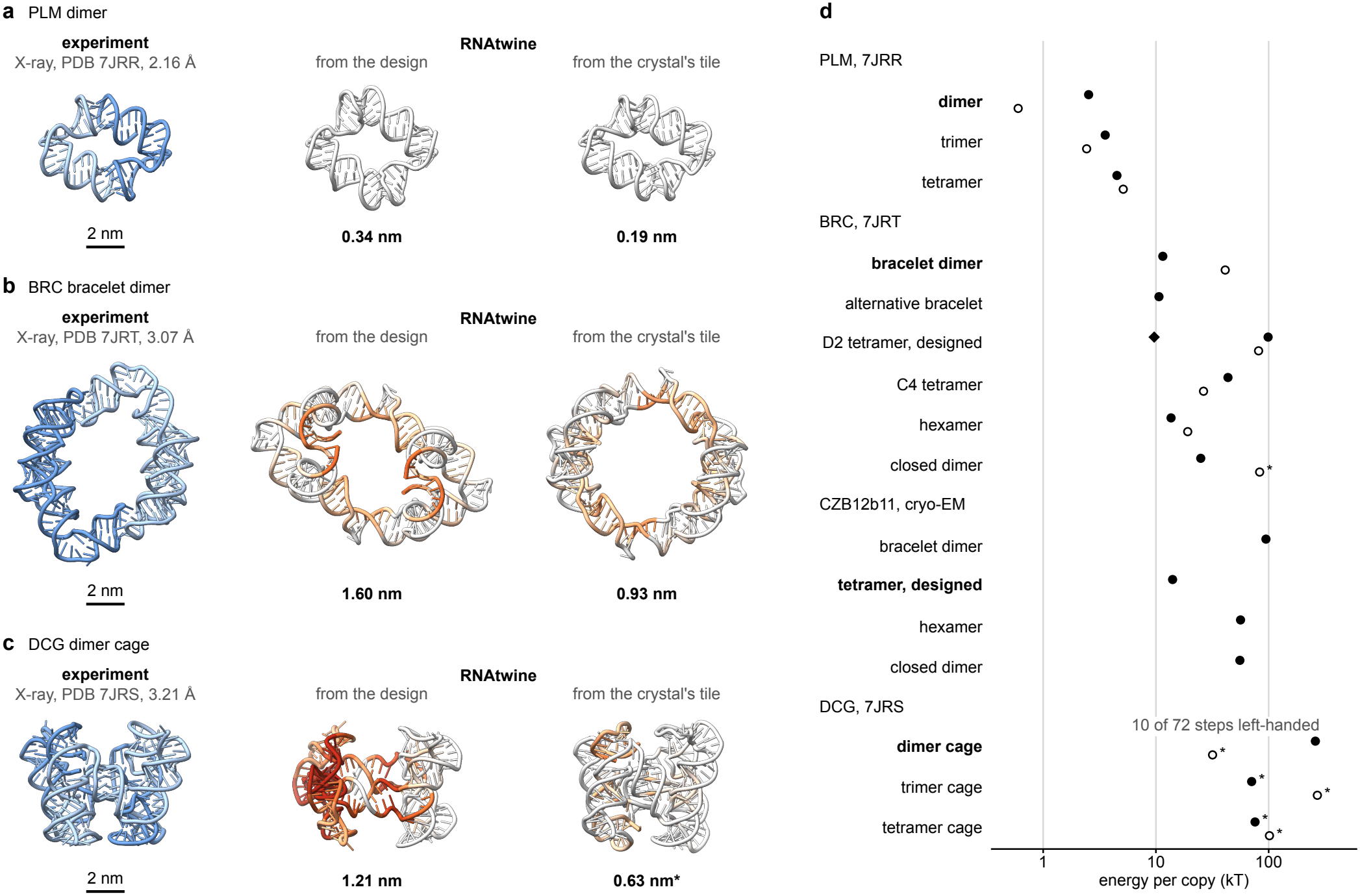
RNAtwine against three crystal structures of designed homo-oligomers. **a**–**c**, One deposit of Liu et al. (2021) per row: the crystal structure (blue, the second copy darker), the model RNAtwine relaxes from the design, and the model it relaxes from the crystal’s own tile (chain A of the deposit), each model colored by its bending from the tile it was relaxed from (as in Fig. 1a). The design is the tile drawn by ROAD RNAbuild from the sequence and dot-bracket structure, as for the paper’s other bKL tiles, so only the middle model is a prediction. Each model is superposed on the crystal structure by the C1^′^ atoms of both copies and shown in the crystal’s view at 2.5 mm per nm (2-nm bars); under it is its C1^′^ rms from the crystal; *, the relaxation stalled (Supplementary Note 1). **a**, PLM, a flat dimer joined by two KLs (7JRR, 2.16 Å). **b**, BRC, designed as a D2 tetrameric bKL cage, crystallized as a bracelet dimer (7JRT, 3.07 Å). **c**, DCG, the redesigned cage tile with a T-junction and two K-turns, which crystallized as a dimer cage (7JRS, 3.21 Å); the model from the design has 10 of its 72 stacked steps left-handed. Why 7JRT and 7JRS are not reproduced from the design is in Supplementary Note 3. **d**, The energy per copy of every state of each tile (*k*_B_*T* = 4.28 pN nm; log scale) from the design (filled) and from the crystal’s tile (open), with the states of CZB12b11 (Liu et al., 2020), whose tetrameric cage was seen by cryo-EM, beside those of BRC; bold, the state in the experiment. The filled diamond is the BRC D2 tetramer relaxed from copies not spread apart first, the setting of the CZB12b11 setups; from the default start it stays trapped (98.9 *k*_B_*T* per copy, filled circle). *, stalled, so the energy bounds that state from above; every DCG relaxation but the dimer from the design stalled, and their order is provisional.

**Figure S7.**
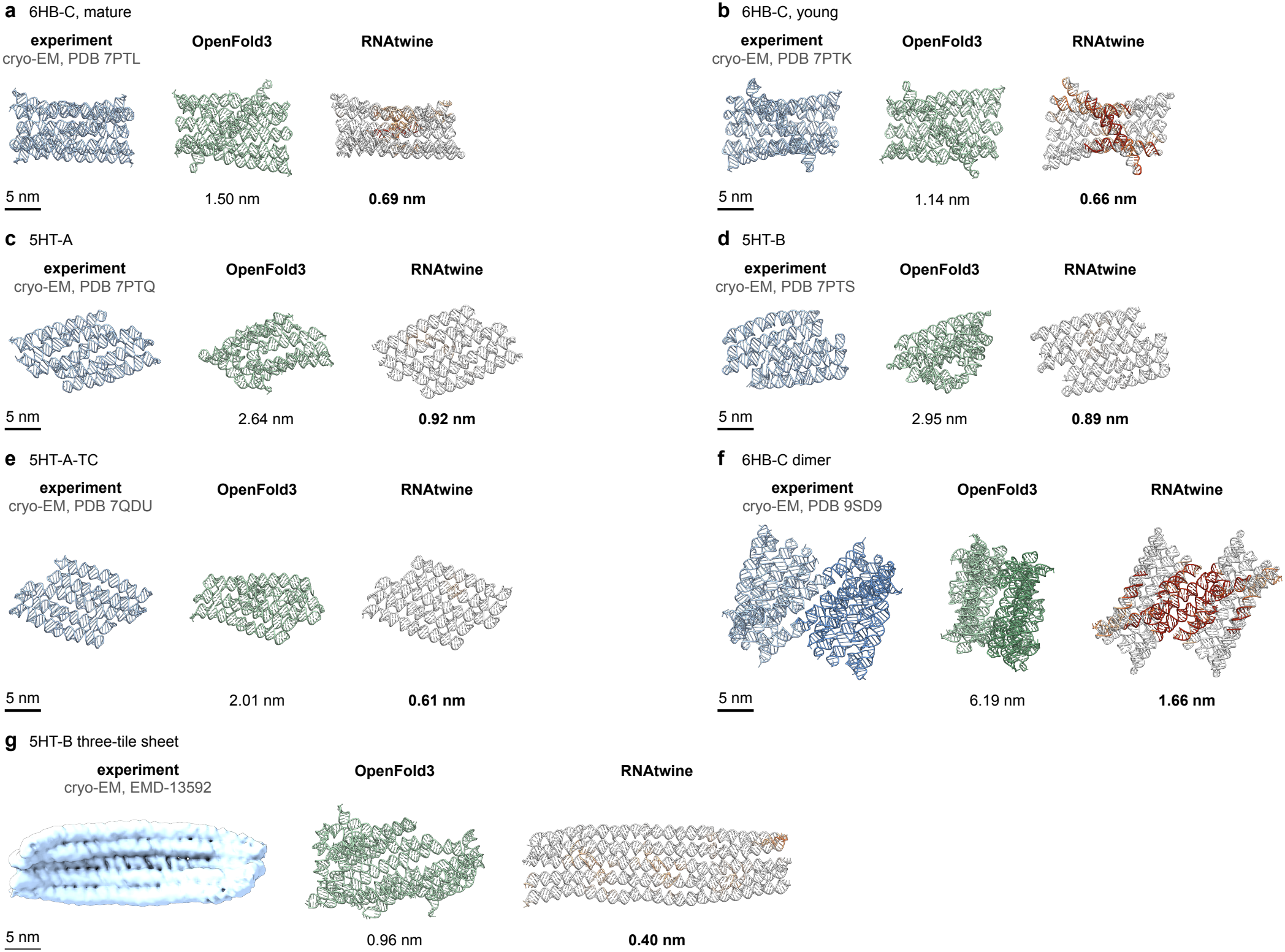
RNAtwine and OpenFold3 against the experiments of the same sequence. Each panel shows the experiment (blue), the sample that OpenFold3 ranks first of five, given the sequence only (green; Supplementary Note 3), and the RNAtwine model relaxed from the design, colored by its bending from the design as in Fig. 1a, in one view at 1 mm per nm (5-nm bars). Both models are superposed on the deposit, and the number under each is its C1^′^ rms from the deposit (a–f) or its two-sided distance from the map (g). **a**, 6HB-C mature (7PTL) and **b**, young (7PTK), which share one sequence, so that OpenFold3 returns one set of samples for both. **c**, 5HT-A (7PTQ), **d**, 5HT-B (7PTS) and **e**, 5HT-A-TC (7QDU). **f**, The 6HB-C dimer through loop 5 (9SD9), with OpenFold3 given two copies of the sequence; the second copy of the experiment and of the prediction is drawn darker. **g**, The 5HT-B three-tile sheet against its map EMD-13592, mirrored to the hand of the RNA, each model placed by the fit of Fig. 2c.

**Table S4.** RNAtwine and OpenFold3 on one measure per structure. The C1^′^ rms from the deposit after superposition, or for the sheet the two-sided distance between model and map (Supplementary Note 3), of the RNAtwine model, of the sample OpenFold3 ranks first and of the closest of its five samples.

| structure | measure (nm) | RNAtwine | OpenFold3, ranked first | OpenFold3, best of five | ranked first / RNAtwine |
|---|---|---|---|---|---|
| 6HB-C, mature (7PTL) | C1′ rms from the deposit | 0.69 | 1.50 | 1.21 | 2.2 |
| 6HB-C, young (7PTK) | C1′ rms from the deposit | 0.66 | 1.14 | 0.77 | 1.7 |
| 5HT-A (7PTQ) | C1′ rms from the deposit | 0.92 | 2.64 | 2.26 | 2.9 |
| 5HT-B (7PTS) | C1′ rms from the deposit | 0.89 | 2.95 | 2.47 | 3.3 |
| 5HT-A-TC (7QDU) | C1′ rms from the deposit | 0.61 | 2.01 | 2.01 | 3.3 |
| 6HB-C type-1 dimer (9SD9) | C1′ rms from the deposit | 1.66 | 6.19 | 6.19 | 3.7 |
| 5HT-B three-tile sheet (EMD-13592) | two-sided distance from the map | 0.40 | 0.96 | 0.96 | 2.4 |

Every model is shown lying flat, in the orientation in which its heavy atoms span the smallest height. For chains, strips and ladders, the orientation is taken from the two copies nearest the middle. Only the face that lies up, the rotation in the plane and the position are then fitted, to put the most C1^′^ atoms within the particle’s outline. The outline is the leveled height above half the particle’s height for raw scans, and the gray level above Otsu’s threshold for published images. Rings and other compact particles are shown whole, and for chains and fibers each window lies within the image, so models longer than it run out of the window.

### Chains, fibers and ladders

ROAD tiles (Geary et al., 2021) whose joins tilt the tile planes by 25–57^◦^ per tile as relaxed, and bend in the tile’s plane by at most 20^◦^, form coiled fibers. Tiles whose joins bend in the tile’s plane by 34–82^◦^ close into flat rings. Relaxed as open chains of eight, these four tiles coil with fewer tiles per turn than their rings on mica: 4.4, 4.4, 4.7 and 6.6 for 3H-4DT, Trapazoid-120, 3H-2DT and 3H-3DT, against rings of five, five, six and eight. Only the coil of 3H-4DT, which rises 4.2 nm per turn, is flat enough for its fifth tile to lie on its first. Among the further comparisons with AFM (Supplementary Fig. S8), the chain of eight ZigZag-B-2X tiles, a fiber on mica, stalls with hard clashes and mirrored helix steps (Supplementary Note 1), which marks a chain that the model finds frustrated. The bKL tiles, drawn from their published sequences and secondary structures with ROAD RNAbuild, are joined only through their two bKL sites, so the model has no contacts between ladders. LCS16 and LZB19/47, which appear about twice as thick in the published images (Liu et al., 2020), relax as single ladders.

### Ring size

Each ring-forming tile was relaxed as a ring and as an open chain at every size around its published size (Supplementary Fig. S9). Each ROAD ring was started as built and from the relaxed rings of the two neighboring sizes, and the lowest that ends free of mirrored steps is kept; for the Trapazoid-120 ring of four this is the ring relaxed from the ring of five, because the ring of the scan stays mirrored (Supplementary Note 1). Every ring and every open chain that enters a closure cost converges without a hard clash. Closure costs are positive, except that the LZB14 ladder closes into rings of 17 to 20 tiles at no elastic cost (−0.09 to −0.01 *k*_B_*T* per tile). What a ring gains by closing, the pairing energy of its last join, is not in the elastic energy. For 3H-3DT and Trapazoid-120 the published size, eight and five tiles, is the model’s lowest, and the 3H-3DT rings of seven, nine, ten and six lie 0.05, 0.09, 0.25 and 0.34 *k*_B_*T* per tile above eight and that of five 1.08 *k*_B_*T*. The lowest ring of 3H-2DT has five tiles and that of 3H-4DT four, with the published six and five 0.09 and 0.27 *k*_B_*T* per tile above them, and the 3H-4DT rings of six and seven 1.30 and 2.56 *k*_B_*T* per tile above five. 3H-3DT closes at every size from six to ten tiles within 0.34 *k*_B_*T* per tile, whereas the other three tiles have two, two and one sizes within 1 *k*_B_*T* per tile of their lowest. On mica the rings of 3H-3DT spread most in diameter, with a coefficient of variation of 0.32 over 59 closed rings of any size against 0.13–0.16 for the other three tiles. For the bKL rings RZB14/25 and LZB14 the published size is not the lowest but lies within 1 *k*_B_*T* per tile of it.

**Figure S8.**
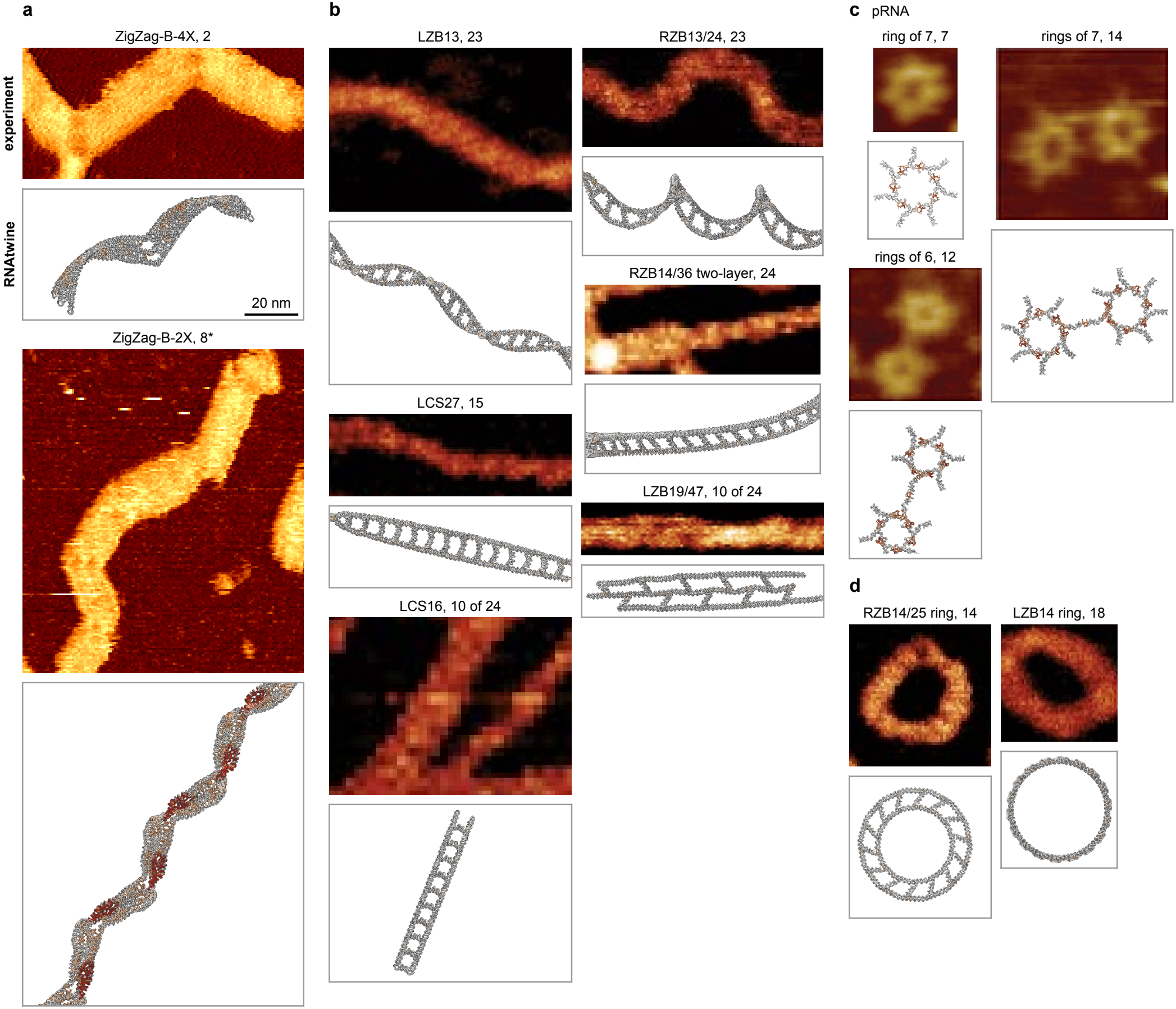
Further comparisons with AFM. Each published or raw AFM image is drawn above the relaxed RNAtwine model of the same design, all at one scale (0.405 mm per nm; 20-nm bar in **a**); each copy is colored by its bending from the design (as in Fig. 1a). After each name, the number of copies relaxed. **a**, ROAD chains (Geary et al., 2021), raw AFM height on mica. *, stalled. **b**, bKL ladders and a two-layer filament (Liu et al., 2020), AFM as printed; for the two long ladders, ten of the 24 copies are drawn. **c**, A pRNA ring of seven subunits, relaxed from a flat star, and pairs of rings of six and of seven joined foot to foot (Shu et al., 2013), each pair relaxed from the flat start, AFM as printed. The insets carry no scale bar; their scale is estimated from the field image (Methods), and the model windows in **c** are larger than the insets, to hold whole models. **d**, bKL rings (Liu et al., 2020), AFM as printed.

**Table S5.**
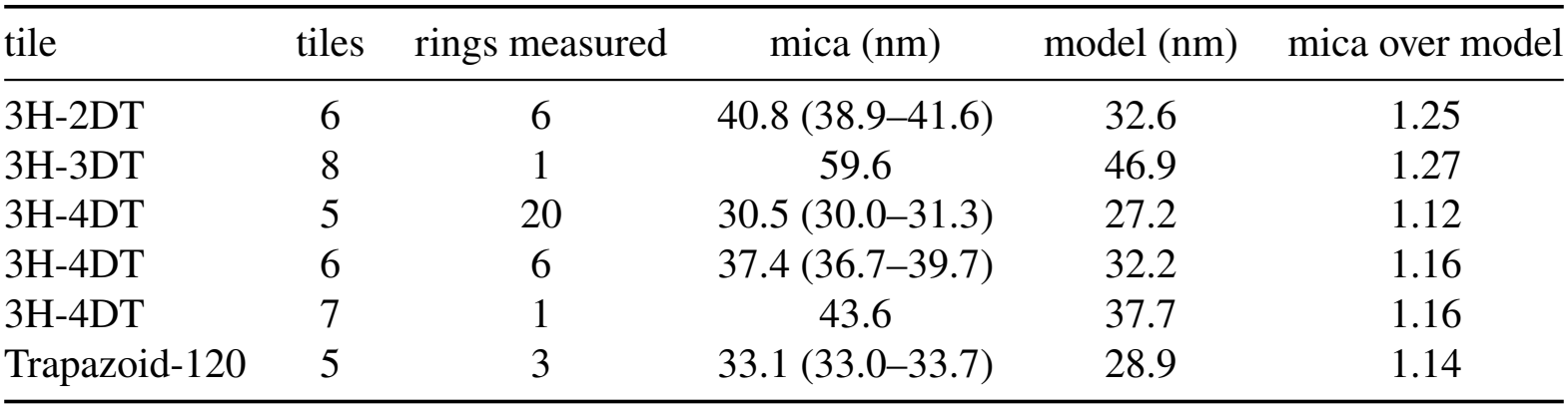
Ring diameters on mica and in the model. Centerline diameter, the midpoint of the inner and outer edges of the ring along 360 rays from the center of its hole: the median over the rings measured in the published scans of Geary et al. (2021), with quartiles, and the same measure on the footprint of the relaxed model laid flat. The scans are at the scanner’s nominal calibration.

| tile | tiles | rings measured | mica (nm) | model (nm) | mica over model |
|---|---|---|---|---|---|
| 3H-2DT | 6 | 6 | 40.8 (38.9–41.6) | 32.6 | 1.25 |
| 3H-3DT | 8 | 1 | 59.6 | 46.9 | 1.27 |
| 3H-4DT | 5 | 20 | 30.5 (30.0–31.3) | 27.2 | 1.12 |
| 3H-4DT | 6 | 6 | 37.4 (36.7–39.7) | 32.2 | 1.16 |
| 3H-4DT | 7 | 1 | 43.6 | 37.7 | 1.16 |
| Trapazoid-120 | 5 | 3 | 33.1 (33.0–33.7) | 28.9 | 1.14 |

Tiles were counted on the published ROAD scans from the corners of each ring’s centerline, only at 1 nm per pixel or finer. On a reference of 31 rings counted by eye, 25 of the 26 counted views were correct and 28% were withheld as uncertain. This leaves 27 counted rings of 3H-4DT, six of 3H-2DT, each of six tiles, one of 3H-3DT, of eight tiles, and none of Trapazoid-120.

Ring diameters, measured as on mica on the footprint of the relaxed model laid flat, test the size of the models (Supplementary Table S5). The rings on mica are wider than the models by a factor of 1.12–1.27, similar for every tile and size, as an error of the lateral scale would be. A model that is too small by the same factor would give the same table, so the scans do not separate the two.

### Tilings of alphaKL rings

Two assemblies were built from rings relaxed alone, joined edge to edge through the alphaKL loop in both directions and the self-complementary site, and relaxed as one: a vertex of one ring of six and two rings of five (16 tiles), and a 3 × 3 sheet of rings of four (36 tiles). The vertex converged with all 57 KLs formed and the sheet, continued once after a failed line search, with all 144, neither with a hard clash. Both are shown beside the AFM images of the alphaKL ring networks of Geary et al. (2026) in Fig. 4b, and because the model has no surface both relax out of plane, where adsorption on mica would flatten them.

### ROCK assemblies

Each of the four ROCK assemblies of Liu et al. (2022) was built from a deposited monomer: 7EZ0 for TetGI-T and TetGI-D, 1U6B for AzoGI-T and 3F2Q for FMNrsw-T (Su et al., 2021; Adams et al., 2004; Serganov et al., 2009). The monomer was imported, the two halves of a 120KL were grafted in pyFuRNAce at the published sites, and the assembly was relaxed with the grafted loop as the join between copies. The single-copy maps (EMD-24283, EMD-24284, EMD-24282) are completed by their own symmetry about the axis through the center of the reconstruction box, and where a deposited copy exists (7R6N, 7R6M) the reference assembly is rebuilt from it about that axis. For the trimers, copy spacing is the spacing of the lobe centroids of the map against that of a density computed from the model and contoured to the map’s volume. For the dimer it is the centroid spacing of the core C1^′^ atoms against the rebuilt dimer. TetGI-T, which closes 24% tighter than its map (Supplementary Table S6), lies 2.2 nm C1^′^ rms from the ring rebuilt from 7R6N (matched by sequence, 348 of 386 nt per copy). Its join places successive copies of the drawn tile on a steep helix (124^◦^ turn, 5.2 nm rise per copy), whereas the AzoGI-T and FMNrsw-T joins are nearly flat (125–132^◦^, under 0.8 nm rise).

**Figure S9.**
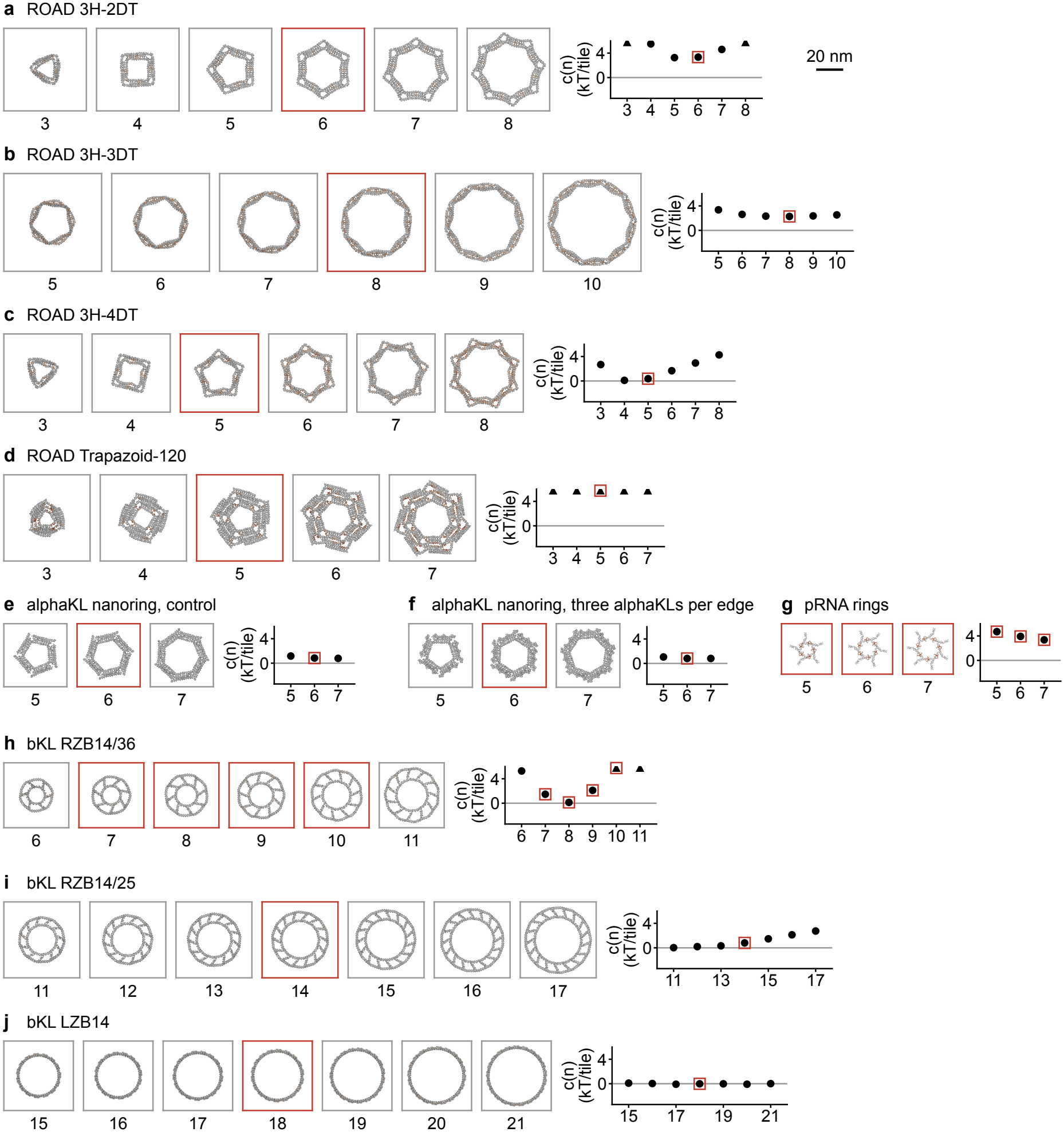
Every ring of every size scanned. Each ring-forming design relaxed as a ring at every size scanned, in top view at 1/5 mm per nm (20-nm bar); each copy is colored by its bending from the drawn tile (as in Fig. 1a), and the published sizes are framed in red. Right of each series, its closure cost per tile *c*(*n*) against the number of tiles *n*, as in Fig. 4: red square, a published size; triangle, off scale. **a**–**d**, The ROAD tiles (Geary et al., 2021); each ring is the lowest of its starts, including starts taken from a relaxed ring of the next size. **e**, **f**, The alphaKL nanorings of Geary et al. (2026), without alphaKLs (control) and with three per edge. **g**, pRNA rings of five, six and seven subunits (Shu et al., 2013), relaxed from the flat start; every size is published. **h**–**j**, bKL rings (Liu et al., 2020); LZB14 is an open ladder in its design. Where a start ended with mirrored helix steps, the lowest other start is shown (the Trapazoid-120 ring of four), or the ring relaxed once more from its own all-atom model, which has none (the RZB14/25 ring of 15 and the RZB14/36 ring of 11). Every ring converged with no hard clash.

**Table S6.** ROCK assemblies. Copy spacing of the model and of the cryo-EM reference (Supplementary Note 4), final energy, hard clashes, and per-copy C1^′^ rms against the structure the copy was imported from. All four relaxations converge with every join formed.

| assembly | map | copy against | spacing, model (nm) | spacing, cryo-EM (nm) | difference | *E* (pN nm) | hard clashes | copy rms (nm) |
|---|---|---|---|---|---|---|---|---|
| TetGI-T | EMD-24283 | 7R6N | 7.84 | 10.33 | −24.1% | 23.81 | 0 | 0.24 |
| AzoGI-T | EMD-24284 | 1U6B<sup>*a*</sup> | 9.22 | 9.70 | −4.9% | 39.52 | 0 | 0.32 |
| FMNrsw-T | EMD-24285 | 3F2Q | 7.12 | 7.41 | −3.8% | 27.99 | 0 | 0.30 |
| TetGI-D<sup>*b*</sup> | EMD-24282 | 7R6M | 10.44 | 10.16 | +2.8% | 27.85 | 0 | 0.56 |

<sup>a</sup> 1U6B is a pre-2S *Azoarcus* intron with a bound 3′ exon; the cryo-EM construct is post-2S.
<sup>b</sup> TetGI-D: copy rms over the core C1′ atoms against 7R6M, and copy spacing over the core against the dimer rebuilt from 7R6M. The value given is that of the lowest of three starts; a second ends 10<sup>−5</sup> *k*<sub>B</sub>*T* higher at 6.8% tighter, so the energy does not fix this spacing.

### Assemblies of different units

The squares and the antiprism are assemblies of different designs, one unit per copy, with corners from a modeled RA unit, the three-way junction of 4V4Q (Schuwirth et al., 2005) and the tRNA core of 1SER (Biou et al., 1994) with ideal acceptor and anticodon arms. The TO1-2 antiprism was relaxed from two starting placements, a hierarchical one and one with straight tail edges, which end with all joins formed at 328.08 and 343.94 pN nm. In both, the two squares are turned 41.3^◦^ and 37.0^◦^ against each other, where 30^◦^ was designed. The projection of the lower, hierarchical model, the one image computed from a model in this paper, is compared with four cryo-EM class averages in Supplementary Fig. S10. The pRNA rings were built from chain K of 7JQQ (Woodson et al., 2021) carrying the extended loops of Shu et al. (2013), with each join between subunits, and the foot-to-foot duplex, an A-form helix. Because the single-stranded region of each subunit (nucleotides 40–65) lets its arm turn, the shape of a ring depends on its start, and for comparison with AFM the rings and the foot-to-foot pairs are relaxed from starts laid flat. For pairs of rings of five, six and seven subunits, four starts each end with every join formed within 0.71 *k*_B_*T* of one another, the flat start lowest or within 10^−5^ *k*_B_*T* of the lowest, in poses that differ. Four of these twelve stall with a Newton decrement of 0.0011 *k*_B_*T* or less, and the bend start of the rings of seven ends abnormally (Supplementary Note 1). On mica every pair appears as two lobes side by side, a pose set by adsorption, which the model does not contain.

### Supplementary Note 5. All-atom models

#### Building the all-atom model

Each stack is fitted with an ideal A-form helix, bent as in the network, and a short paired run takes the frame of the helix it abuts. Each KL is placed as a rigid unit from a deposited loop (6-bp loops from the 7PTQ motif, 120KLs from 2BJ2) and refitted as a rigid body by Powell’s method (Powell, 1964), and bulges, loops and backbone steps are then built and repaired. At a crossover, the two ideal helices present the O3^′^ and P atoms of the crossing step on the wrong sides, 5–9 Å apart. In the 88 crossovers of five deposited RNA origami structures, the step closes because the sugar of the first nucleotide turns C2^′^-endo (*δ* above 115^◦^ in 71 of 88) and the backbone of the step takes one of two conformations, found by clustering its seven backbone torsions (34 and 54 crossovers; Supplementary Fig. S11b). The export therefore fits the backbone atoms of the two nucleotides to both conformations, with the bases fixed, keeps the better fit, and closes a crossover that fits neither by rotating its phosphate (Supplementary Fig. S11a). In the mature 6HB-C, 16 of the 20 crossover steps take the fit and four are closed by rotation.

### Steric relief

Because a network with one site per nucleotide cannot see atomic overlaps, the last step of the export clears them by minimizing restraints over the coordinates of every heavy atom, each weighted by the inverse square of its width (Konnert, 1976). Bonds, bond angles and sugar chirality are held at their ideal values and each atom near its placed position, and atoms of residues neither identical nor adjacent in sequence repel below 2.67 Å, with widths at which an overlap is never cleared by distorting covalent geometry. On the two 6HB-C conformers and the 5HT-A, 5HT-B and 5HT-A-TC tiles, relief moves atoms by 0.34–0.38 Å rms, lowers the pairs of heavy atoms closer than 2.6 Å from 358–556 to 0–2 and closes the 1–11 O3^′^–P bonds per structure that backbone repair leaves open.

**Figure S10.**
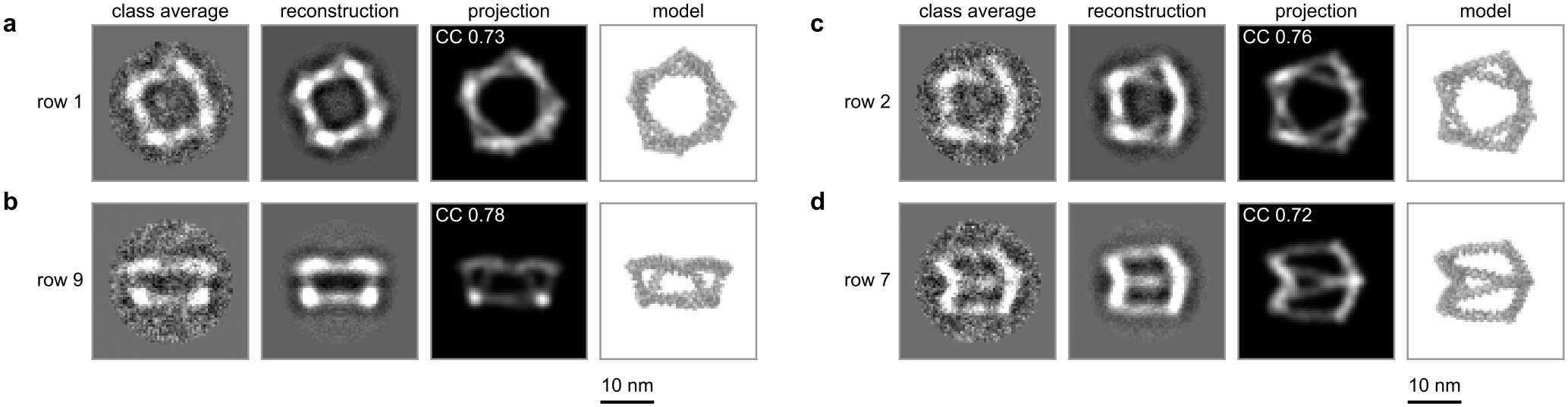
The TO1-2 antiprism against four cryo-EM views. **a**–**d**, Class averages of Severcan et al. (2010) (their Fig. 4c, as printed), the projection of their 24.5-Å reconstruction in the same view, the projection of the relaxed model, and the model in that orientation (10-nm bars). The model’s projection (heavy atoms weighted by atomic number, low-passed like the class average, *σ* = 0.55 nm) is drawn at the printed scale, not fitted. Orientations are searched over 1,650 view directions and in-plane rotations in 5^◦^ steps and scored by the correlation coefficient within 11 nm of the center (CC, printed for the view shown). The views shown were picked by eye near the best orientations, which score 0.75, 0.85, 0.81 and 0.81. As controls, phase-scrambled class averages reach at most 0.48, 0.51, 0.43 and 0.52, and each class average at the best orientations found for the other eight reaches 0.70, 0.85, 0.75 and 0.77. The scores are far above the first control, but the second fails: it nearly equals the best orientation, and equals it for row 9, so the correlation shows the particle’s size and overall shape and does not single out the view.

Each relaxed model is written as an all-atom structure (Methods), and Supplementary Table S7 gives its backbone geometry, its atomic overlaps and its validation by DNATCO, beside the same measures on deposited structures. Every backbone bond is closed as a result and, in the models of origami designs, no two heavy atoms of residues not adjacent in sequence lie closer than 2.2 Å. By the criteria of DNATCO, 96–98% of the bond lengths and angles of these models lie in the preferred tier, as in the cryo-EM structures of the same designs. Every KL is placed as a rigid unit from a deposited loop, so its interface is that of the deposit: the two 120KL cores of the TetGI-D dimer lie 0.73 and 0.83 Å backbone rms from 2BJ2, the minimized average of 1BJ2. Both exports of the relaxed mature 6HB-C start a simulation: in oxDNA with the oxRNA2 interaction, 2,000 Monte Carlo steps with a capped backbone force bring every backbone distance into range, after which molecular dynamics runs without error, and in OpenMM with the Amber OL3 force field, once the 5^′^ phosphate of the first residue is removed, energy minimization moves the heavy atoms by 0.098 nm rms and molecular dynamics runs with finite energies. The export does not hold the backbone conformation where helices meet: at crossovers, loops and junctions most steps fall outside the conformer classes, and the A-form steps score lower than in most of the deposits. The TetGI-T trimer, rebuilt from a natural RNA, scores lowest of the models, and it has fewer overlaps than the two deposits it is built from.

### Relaxation into maps

Relaxed into the map of 7PTL (4.9 Å), the mature 6HB-C comes to 0.28 nm C1^′^ rms of the atomic model, from 0.69 nm, and its correlation with the half-map that the fit never reads rises from 0.43 to 0.76 (Supplementary Fig. S12a). The young conformer, relaxed into the same map, comes no closer than 0.48 nm, because its clasp cannot change isomer during the fit, so the search over states has to come first. In the map of 9ZCC (12.2 Å), where both dimers are fitted in the hand of the deposited model, the clasp dimer comes to 0.46 nm of 9ZCC with a held-out correlation of 0.73, and the loop-4 dimer to 0.87 nm and 0.42, at 58 against 79 *k*_B_*T* of strain per copy. The map EMD-13592 is deposited in the inverted hand; relaxed into its mirror image, the three-tile sheet comes to 0.13 nm of the density, and its twist moves from −2.2 to −2.9^◦^ per nm, against −2.8^◦^ per nm measured on the map. The map–model FSC of the sheet then reaches 0.5 at 12 Å, against 34 Å before the fit, 15 Å for a fit into one half-map scored against the other, and 28 Å for three copies of the single-tile structure 7PTS fitted rigidly (Supplementary Fig. S12b; Supplementary Data 1). No helix step turns left-handed in any of these fits, every KL stays formed, and every relaxation converges. A weight taken from the solvent noise alone, 590 to 3,100 times stronger, reaches higher held-out correlations but turns up to 164 helix steps left-handed and opens KLs, because the coarse model can follow the extra signal only by breaking its helices.

**Figure S11.**
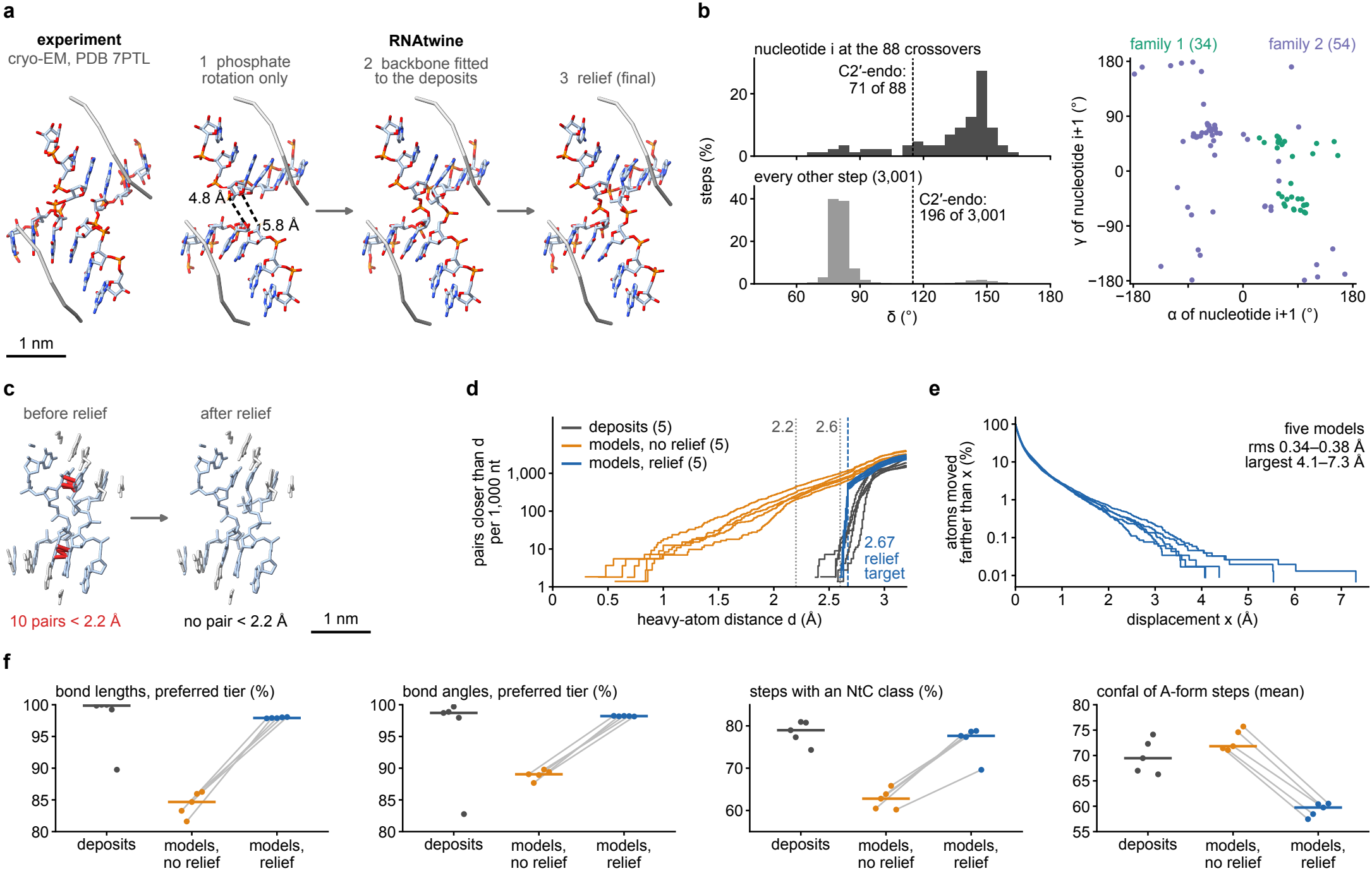
From the relaxed network to the all-atom model. **a**, One double crossover of the mature 6HB-C (steps U101–G102 and A337–C338) in the deposit 7PTL and at three stages of the export, at 8 mm per nm (1-nm bar): closed by phosphate rotation alone, with the crossover backbone fitted to the deposits, and after steric relief. The crossing strands are sticks (residues 99–104 and 335–340) and the strands they pair with gray C1^′^ traces; dashed lines mark O3^′^–P steps outside 1.45–1.75 Å. **b**, The backbone at the 88 crossovers of five deposited RNA origami structures: the sugar pucker *δ* of the first nucleotide against the 3,001 other steps (dashed, 115^◦^), and *α* against *γ* of the second nucleotide, by family. In the mature 6HB-C, 16 of the 20 crossover steps take the fit and four fall back to phosphate rotation. **c**, Steric relief at another double crossover (steps U472–C473 and A594–G595): red sticks join heavy atoms closer than 2.2 Å in residues neither identical nor adjacent in sequence, and only atoms within 8 Å of these pairs are drawn. **d**, Such pairs closer than *d*, per 1,000 nt, in the five deposits and in the models of the same designs without and with relief (dashed, the relief target, 2.67 Å). **e**, The share of atoms that relief moves farther than *x*. **f**, DNATCO grades of the five deposits and of the five models without and with relief (joined by lines; bars, medians).

**Figure S12.**
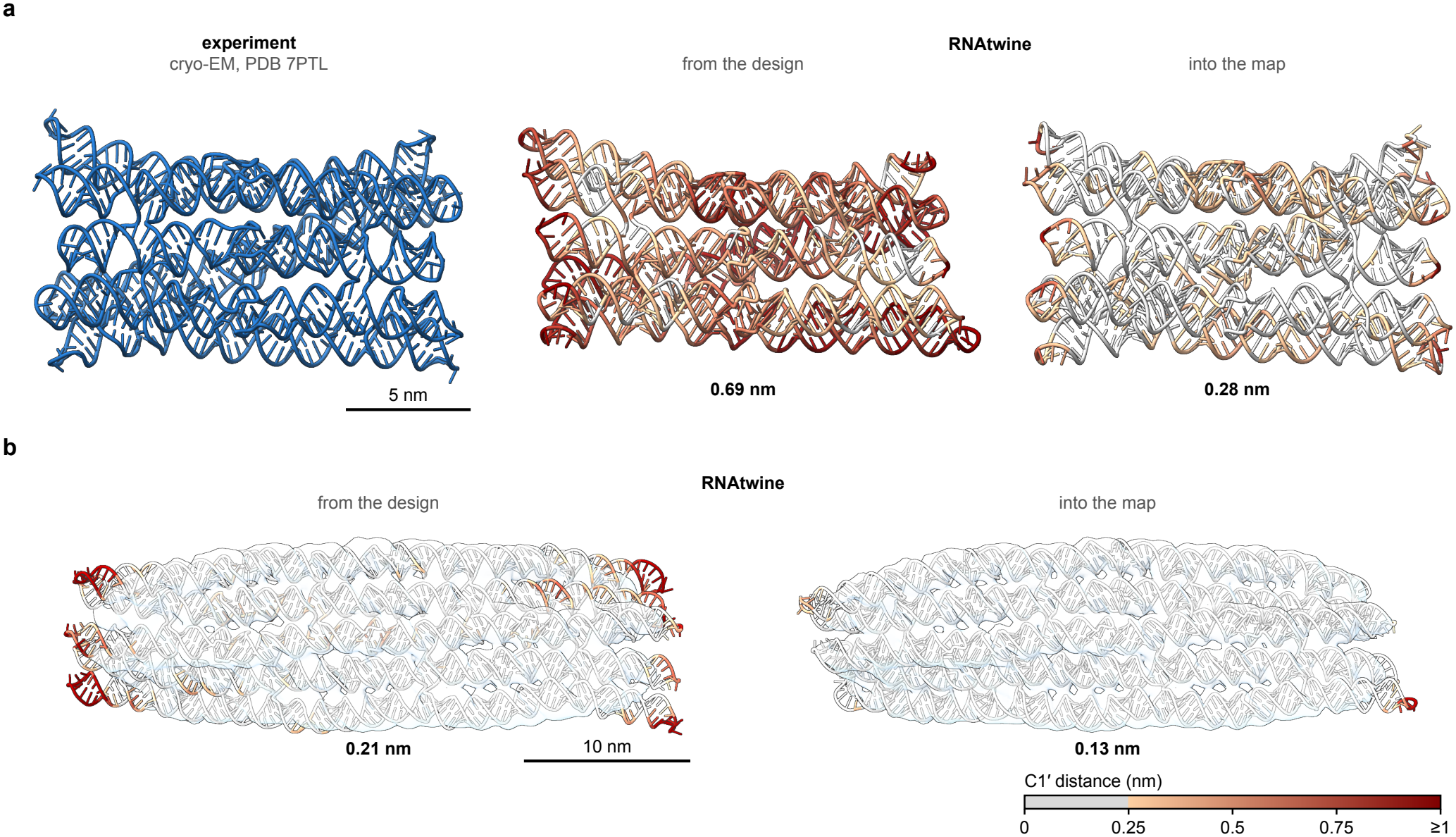
Relaxation into cryo-EM maps. Each nucleotide of a relaxed model is colored by its C1^′^ distance, from gray below 0.25 nm to dark red at 1 nm and beyond. **a**, The mature 6HB-C: the deposited model 7PTL (blue; cryo-EM, 4.9 Å), the model relaxed from the design and the model relaxed into the map of 7PTL, each superposed on 7PTL and colored by its distance from it, with its C1^′^ rms from 7PTL under it; the relaxation reads only the map (3 mm per nm). **b**, The three-tile 5HT-B sheet in the mirror image of its map EMD-13592 (6.5 Å; surface, the authors’ contour), relaxed from the design and placed by a rigid fit, and relaxed into the map; colored by the distance to the density, with the mean C1^′^ distance to the density under each (2 mm per nm). The map–model FSC reaches 0.5 at 34 Å for the model from the design and at 12 Å for the model relaxed into the map. The model relaxed into the map is Supplementary Data 1.

A relaxed model is a starting point for building into a map: it carries the sequence and topology of the design and is already bent and twisted toward the density. Refinement has the most to do at crossovers, loops and junctions, for which DNATCO writes restraints. The predicted states can also serve, low-pass filtered, as the starting references of a 3D classification, and because references can bias a classification toward their own shapes, such a sorting has to be confirmed by reconstructions made without them. A state that forms too rarely to appear as a class can be searched for directly, by template matching in micrographs or tomograms, the way known structures are located in cryo-ET.

**Table S7.** Backbone geometry, overlaps and conformation of the exported all-atom models, with the deposits they are compared with or built from, scored in the same way. O3^′^–P: the bond that joins successive nucleotides; in every structure of the table for which it was measured, all of these bonds lie within 1.5–1.7 Å. Overlaps: pairs of heavy atoms closer than 2.2 Å in residues not adjacent in sequence, per 1,000 nt. The other columns are from DNATCO v5.0 (Černý et al., 2026a), standalone release 5.0.20260902, which counts dinucleotide steps: the steps assigned to a conformer class (NtC), the mean confal score with its percentile among nucleic-acid structures in the PDB, the confal score of the steps whose closest conformer is in the A-form class, the share of the other steps (crossovers, loops, junctions) that are assigned, and the bond lengths and angles of concern by the NA-VAL criteria (Černý et al., 2026b). A dash marks a structure that was not scored on that measure.

| structure | nt | median O3′–P (Å) | longest O3′–P (Å) | overlaps per 1,000 | steps | NtC assigned (%) | confal, mean (percentile) | confal, A-form | other steps assigned (%) | lengths of concern | angles of concern (%) |
|---|---|---|---|---|---|---|---|---|---|---|---|
| *relaxed RNAtwine models* |  |  |  |  |  |  |  |  |  |  |  |
| 6HB-C, mature | 720 | 1.60 | 1.64 | 0.0 | 738 | 77.6 | 49 (57) | 58 | 10 | 0 | 0.23 |
| 6HB-C, young | 720 | 1.60 | 1.63 | 0.0 | 742 | 77.4 | 51 (60) | 58 | 11 | 0 | 0.27 |
| 6HB-C type-1 dimer | 1,440 | 1.60 | 1.64 | 0.0 | 1,480 | 78.2 | 50 (60) | 58 | 12 | 2 | 0.32 |
| 6HB-C type-2 dimer | – | – | – | – | 1,478 | 77.3 | 50 (57) | 58 | 10 | 4 | 0.28 |
| 5HT-A | 544 | 1.60 | 1.62 | 0.0 | 562 | 78.6 | 52 (64) | 60 | 12 | 0 | 0.32 |
| 5HT-B | 558 | 1.60 | 1.61 | 0.0 | 571 | 78.8 | 51 (62) | 60 | 13 | 0 | 0.26 |
| 5HT-B three-tile sheet | 1,312 | 1.60 | 1.63 | 0.0 | 1,340 | 77.8 | 52 (62) | 61 | 5 | 0 | 0.26 |
| 5HT-A-TC | – | – | – | – | 589 | 69.6 | 48 (53) | 60 | 0 | 1 | 0.37 |
| 5HT-A-TC, as designed | – | – | – | – | 576 | 76.2 | 50 (57) | 61 | 3 | 1 | 0.43 |
| 3H-3DT ring of eight | – | – | – | – | 3,308 | 72.9 | 51 (60) | 61 | 1 | 4 | 0.42 |
| TetGI-T trimer | 1,158 | 1.60 | 1.66 | 18.1 | 1,204 | 48.1 | 29 (21) | 49 | 2 | 21 | 3.23 |
| *deposits* |  |  |  |  |  |  |  |  |  |  |  |
| 7PTL (6HB-C, mature) | – | – | – | – | 742 | 79.0 | 55 (69) | 67 | 33 | 1 | 0.07 |
| 7PTK (6HB-C, young) | – | – | – | – | 745 | 77.3 | 57 (73) | 70 | 31 | 0 | 0.07 |
| 9SD9 (type-1 dimer) | – | – | – | – | 1,583 | 53.8 | 27 (19) | 46 | 36 | 0 | 0.01 |
| 7PTQ (5HT-A) | – | – | – | – | 561 | 80.9 | 61 (82) | 72 | 49 | 0 | 0.02 |
| 7PTS (5HT-B) | – | – | – | – | 577 | 80.8 | 62 (83) | 74 | 35 | 10 | 0.49 |
| 7QDU (5HT-A-TC) | – | – | – | – | 580 | 74.3 | 53 (67) | 66 | 22 | 257 | 3.66 |
| 9ZC9 (6HB-C-TC) | – | – | – | – | 758 | 83.5 | 66 (89) | 77 | 30 | 0 | 0.00 |
| 9ZCC (type-2 dimer) | – | – | – | – | 1,529 | 81.0 | 59 (78) | 71 | 31 | 1 | 0.04 |
| 7EZ0 (apo intron) | 414 | 1.61 | 1.64 | 29.0 | 397 | 74.6 | 50 (60) | 67 | 46 | 0 | 0.02 |
| 7R6N (TetGI-T copy) | 366 | 1.60 | 1.62 | 43.7 | – | – | – | – | – | – | – |

### Supplementary Note 6. Using RNAtwine

RNAtwine has two front ends over one pipeline, the command-line program rnatwine, which needs no GPU, and the desktop application, and both are open source (MIT license).

### Installation and input

The command line installs with pip install . from a checkout of the repository, which compiles it and needs Rust 1.98 or newer and a C linker, and the application is built from the same checkout. A design is the pair of files that pyFuRNAce exports (.dat and .txt), and a deposited structure becomes a design with rnatwine import or when it is opened in the application. A finished relaxation can be saved as a run file (.rtrun), which both front ends read again without solving. The library that comes with the program holds the designs of this paper with their setups and the command behind each model of the figures.

### Commands and setups

Each task is one command (Supplementary Table S8), and a run is described by a setup, a plain-text (TOML) file that holds the parameters that differ from the defaults, the role of each KL and, for an assembly, its copies and joins. A setup saved in the application runs unchanged from the command line (relax --config). So that a large assembly can be built in rounds, a setup can name saved runs as blocks ([[assembly.block]]) and the joins between blocks ([[assembly.block_join]]). Each block is then placed by a rigid fit at its joins and the whole is relaxed as one assembly, whose rest geometry remains that of the drawing. A relaxation can also be continued from saved coordinates (relax --start), which changes where it begins and not the energy that is minimized. The three-ring vertices and the sheet of nine alphaKL rings were built from relaxed rings as blocks, and the relaxation of the sheet was continued once (Fig. 4b).

**Table S8.** The commands of RNAtwine. Each task is one command of the program rnatwine, and rnatwine <command> --help documents every option. The last two rows are modes of the application’s program.

| command | what it does |
|---|---|
| inventory, loops, score, report | without solving: a design’s strands, stems and junctions, its KLs with their roles, the energy by term at given coordinates, the report of a saved run |
| relax | relax a design, or an assembly given by a setup (--config), and print the report; --pdb, --write-dat and --save write the all-atom model, the relaxed coordinates and a run file; --start begins from saved coordinates |
| ring-scan | relax one join layout as rings and open chains of several sizes, and report what closing each ring costs |
| export-pdb | write the all-atom model of a run or a design as PDB, or as mmCIF by the file extension, which large assemblies need; --built writes the drawing or an assembly’s placement without solving |
| import | make a design from a PDB, mmCIF or oxRNA structure, with pairs and KLs read from the geometry and cores locked (Supplementary Note 1) |
| pyfurnace-json | write an imported design, or with --coords a relaxed shape, as a pyFuRNAce blueprint |
| adjust | change the length of a stem, dovetail or linker, add a bulge or slide a loop or motif by one base pair (--edit), and relax again after each edit (--relax) |
| compare | compare a run with a structure (PDB or mmCIF), a density map (MRC or CCP4) or another run |
| short-chains, map-coords, validate, ab, discover | batches and tests: the short reference chains of a chain or ring, coordinates of another import in a design’s order, a check of the drawn geometry, one design under two lists of parameters, the designs of a folder |
| RNAtwine --render, --render-one | without a window: draw the 3D view to image files from a script, or one image from flags (--cpu draws without a GPU) |
| RNAtwine --capture | take scripted captures of the application’s window |

### The report

Every relaxation is reported by four numbers: the energy, how the relaxation ended (Supplementary Note 1), the hard clashes and the KLs formed, where a KL counts as formed only when it is in register within 5^◦^ of twist. The report also counts mirrored helix steps and gives the harmonic fluctuation of each nucleotide at 310 K, which the all-atom model carries in its B-factor column.

### The application

The application leads through five steps, which are listed beside its 3D view (Fig. 6). Open reads a design, a pyFuRNAce blueprint, a structure to import or a saved run. Build assigns the role of each KL and what is relaxed, from the tile alone to an assembly of relaxed runs, and draws the relaxation as it runs. Inspect gives the four numbers, lists the runs of the session and compares two runs, or a run with a structure or a density map. Edit changes a length or slides a loop or motif, and relaxes again from the shape on screen. Export saves any run of the session and writes its relaxed coordinates, its all-atom model as PDB or mmCIF, an image or a mesh. The Camera window controls the view and the lighting, which exported images keep.

### Pictures without a window

So that a script or an AI agent can make the pictures of a run, the application’s program, started with --render or --render-one, draws the 3D view to image files with the representation, coloring, camera and lighting of the application. No window is opened, and where there is no GPU the view is drawn on the CPU, as Fig. 6c was.

### The agent skill

The repository includes a skill, a plain-text file that teaches an AI coding agent to drive the command line by task, to ask before long runs and to hand back structures as files. The requests below show the commands that the skill leads an agent to run and what comes back, from a single relaxation to models relaxed into cryo-EM maps; the results are those of the runs reported in this paper. An agent’s wording and choice of commands can vary, but for the same run the numbers do not: results are deterministic and do not depend on the number of threads.

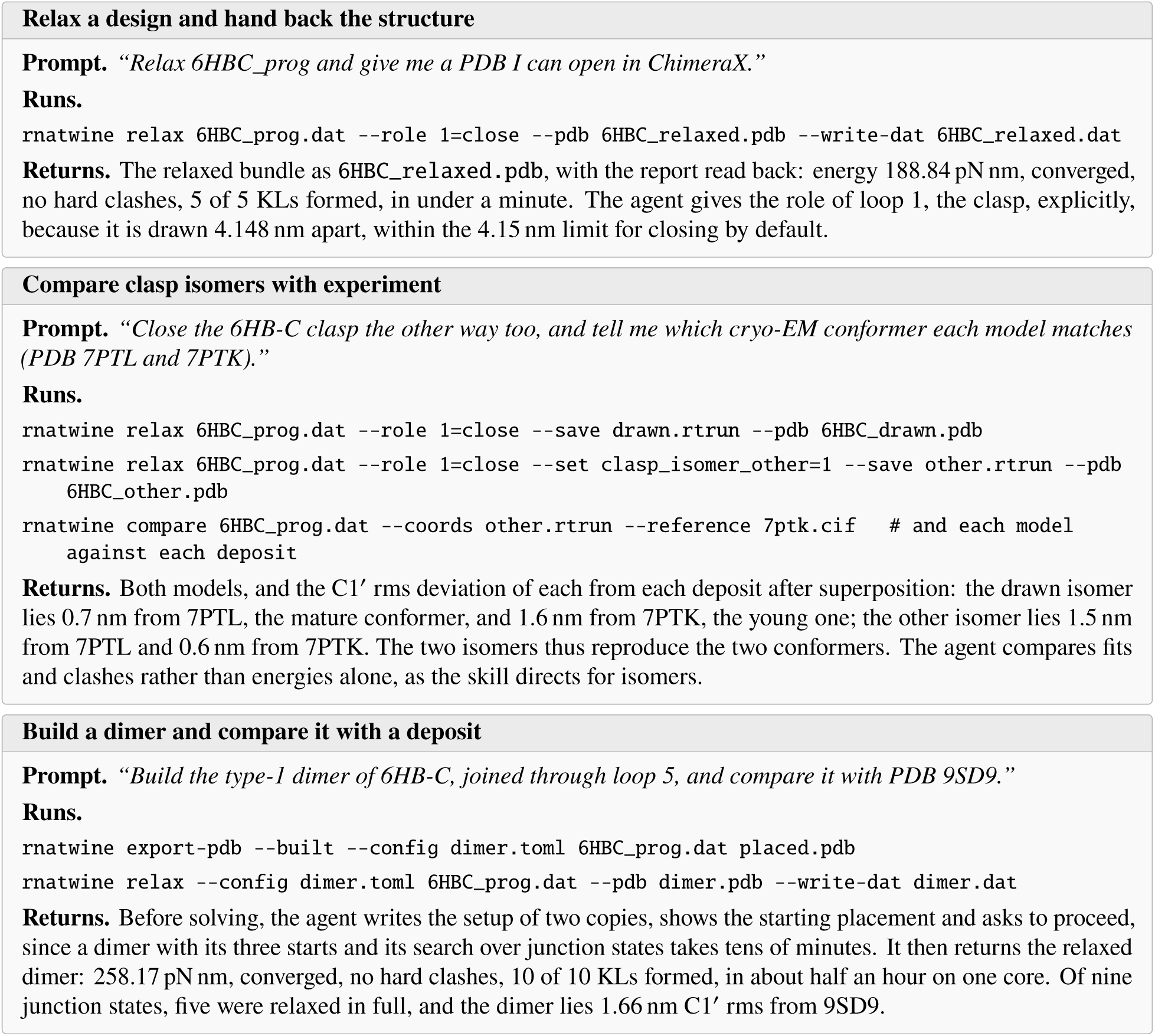
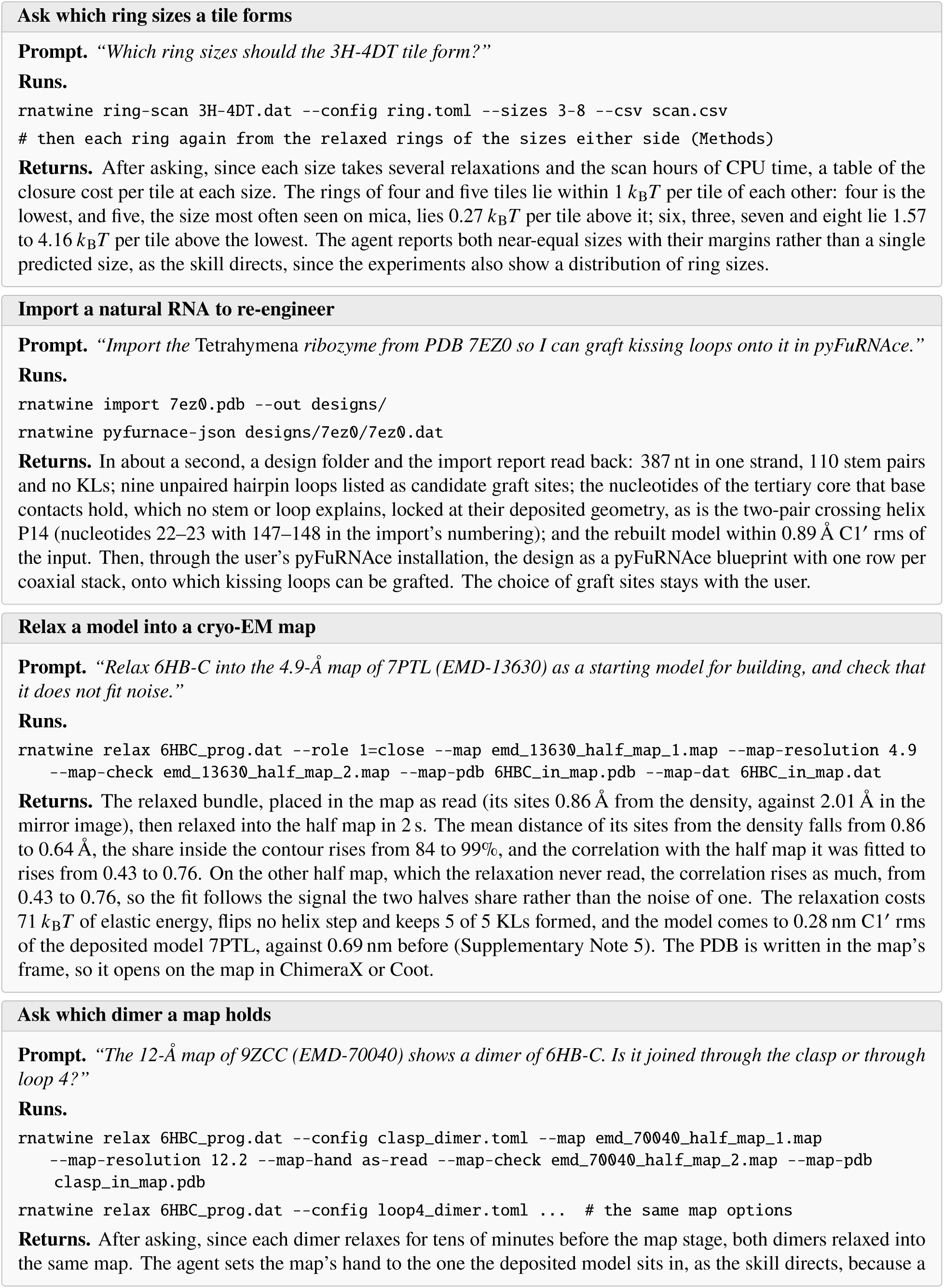
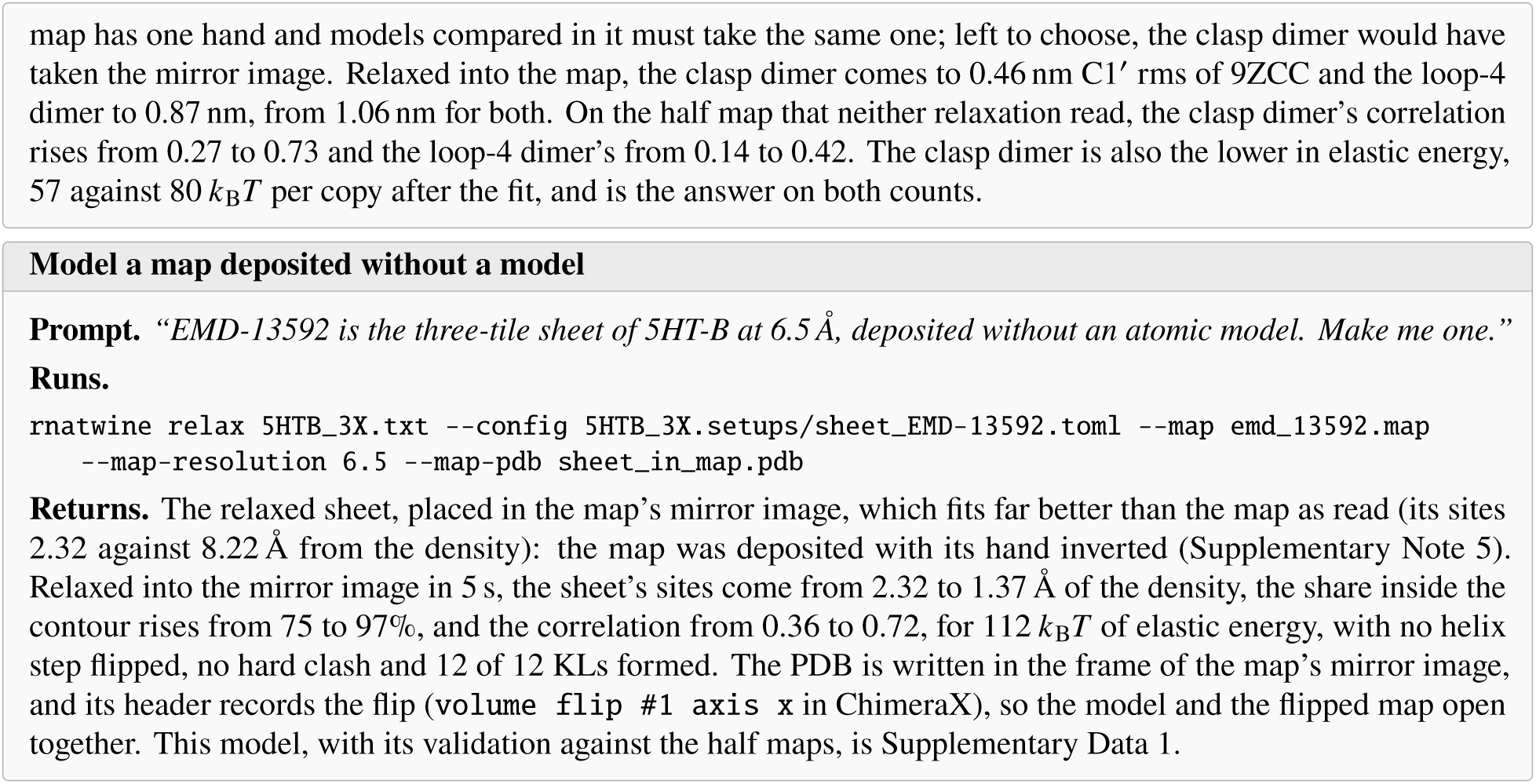

Every control of the application, message of the program and task of the command line is described in the online manual, https://biophysical-engineering-group.github.io/RNAtwine-Manual/.

